# SegTraQ: A toolbox to assess segmentation and transcript assignment quality in spatial transcriptomics data

**DOI:** 10.64898/2026.12.08.772380

**Authors:** Daria Lazic, Matthias Meyer-Bender, Martin Emons, Jieran Sun, Wolfgang Huber

## Abstract

Spatial transcriptomics is a versatile and rapidly evolving technology with broad applications from neuroscience and developmental biology to cancer research. However, users are challenged by a wide choice of plausible computational methods for a fundamental initial data processing step that affects all downstream tasks: segmentation, which comprises delineating cells and assigning transcripts to them. There is a lack of tools that help users assess the quality of segmentation. To address this need, we present *SegTraQ*, a Python package that computes quality metrics covering criteria from cell morphology, transcript coverage, expression purity to vertical overlap of cells. We validated the metrics using simulated data with controlled segmentation errors, and using real data from a tissue fold with vertical overlap between cells. We used *SegTraQ* to identify low-quality samples on a CosMx tissue microarray, and to compare alternative segmentation methods on Xenium and Visium HD data. *SegTraQ* builds on the *SpatialData* format and can be used to detect outlier samples and systematic technical problems, to select a segmentation method for a given dataset, and to guide the development and fine-tuning of methods.

## Introduction

Spatial transcriptomics technologies measure gene expression in tissue sections. Imaging-based platforms, including Xenium [1], CosMx [2] and MERSCOPE [3], detect individual RNA molecules, and sequencing-based platforms, including Visium HD [4], Stereo-seq [5] and Open-ST [6], capture transcripts on spatially barcoded grids. While segmentation-free approaches to analyze such data exist [7–12], users are often interested in the cell-level interpretability that segmentation provides. The segmentation task in spatial transcriptomics has challenges similar to those encountered in histology and cell microscopy: cells can have complex shapes, overlap in three dimensions, and their membranes may not be perfectly detected with the markers used [13–15]. Thus, methods developed for histology and microscopy images, such as *Cellpose* [16] and *Mesmer* [17], are also used in spatial transcriptomics. They delineate cell boundaries from nuclear or membrane stains imaged alongside the transcripts, and each transcript is then assigned to the cell whose boundary contains it.

However, spatial transcriptomics data pose additional challenges. Diffusion [18–20] and optical artifacts [21, 22] can displace transcripts from their cell of origin, an effect we here refer to as *leakage* and which can lead to assignment of transcripts to the wrong cell. Moreover, cells can be split into fragments with partial expression profiles (oversegmentation), be erroneously merged (undersegmentation, leading to the mixing of transcripts of cells), or be missed altogether [23]. Since transcript detection in current spatial transcriptomics technologies is sparse, even a few misassigned transcripts can alter a cell’s expression profile notably and affect downstream analyses such as cell type annotation and differential expression [13, 14, 24, 25]. These challenges have led to the development of transcript-informed segmentation methods, including *Proseg* [26], *BIDCell* [27] and *Segger* [28], which assign transcripts to cells using information beyond membrane-stain-inferred cell boundaries, such as transcript positions and the fact that gene expression is correlated, i.e., organized in cell type- or state-specific expression programs.

In the following, we use the term *segmentation* in this broader sense, for any method that maps the original data to a set of cells, each with (1) its assigned transcripts, which give an estimate of the cell’s gene expression levels, and (2) a two-dimensional contour in one or several *z* layers, from which morphology descriptors can be derived. We consider segmentation an instance of Box’s aphorism “All models are wrong, but some are useful” [29]. Ultimately, usefulness is contingent on the intended end goal. One scientific question may call for detecting changes in cell morphology or tissue architecture, another for accurately assigning each cell to one of a set of predefined cell types, and yet another for detecting trends in the activity of gene expression programs in a subset of cells. In practice, users need an earlier assessment, right after segmentation, by simpler, quantitative and interpretable quality metrics that serve as proxies for downstream usefulness. Such metrics can be used to compare segmentation methods applied to the same data or, for a fixed segmentation method, to identify cells, fields of view or tissue sections of low quality.

## Results

### *SegTraQ* enables quantitative assessment of segmentation quality in spatial transcriptomics

*SegTraQ* (**seg**mentation and **tr**anscript **a**ssignment **q**uality assessment) is a Python package that computes segmentation quality metrics from imaging-based and sequencing-based spatial transcriptomics data, on the per-cell, per-gene and per-sample level. Here, a sample is a field of view or tissue section that was measured and segmented as one unit. *SegTraQ* operates on *SpatialData* objects [30], a common, vendor-independent data format, within the *scverse* [31], and thereby enables comparisons across spatial transcriptomics platforms.

*SegTraQ* organizes its metrics in six modules, which assess both cell boundaries and transcript assignments (Fig. 1a; Supplementary Table 1). The baseline module comprises general summary statistics of a segmentation, including cell, gene and transcript counts, morphometric features of cells and the percentage of unassigned transcripts. The cluster separability module measures how distinct clusters or cell types are in expression space. The region similarity module compares expression across subcellular regions of a cell and its neighbors to identify effects of transcript leakage. The point statistics module describes the spatial distribution of transcripts relative to the boundary and centroid of the cell or its nucleus. The volume module uses the *z* coordinates of transcripts and, optionally, cell shapes in several *z* layers to assess whether segmentation resolves vertical overlap between cells. The supervised module uses a single-cell RNA sequencing reference, or user-provided cell type labels and marker genes, to quantify marker purity and contamination by other cell types.

**Fig. 1.**
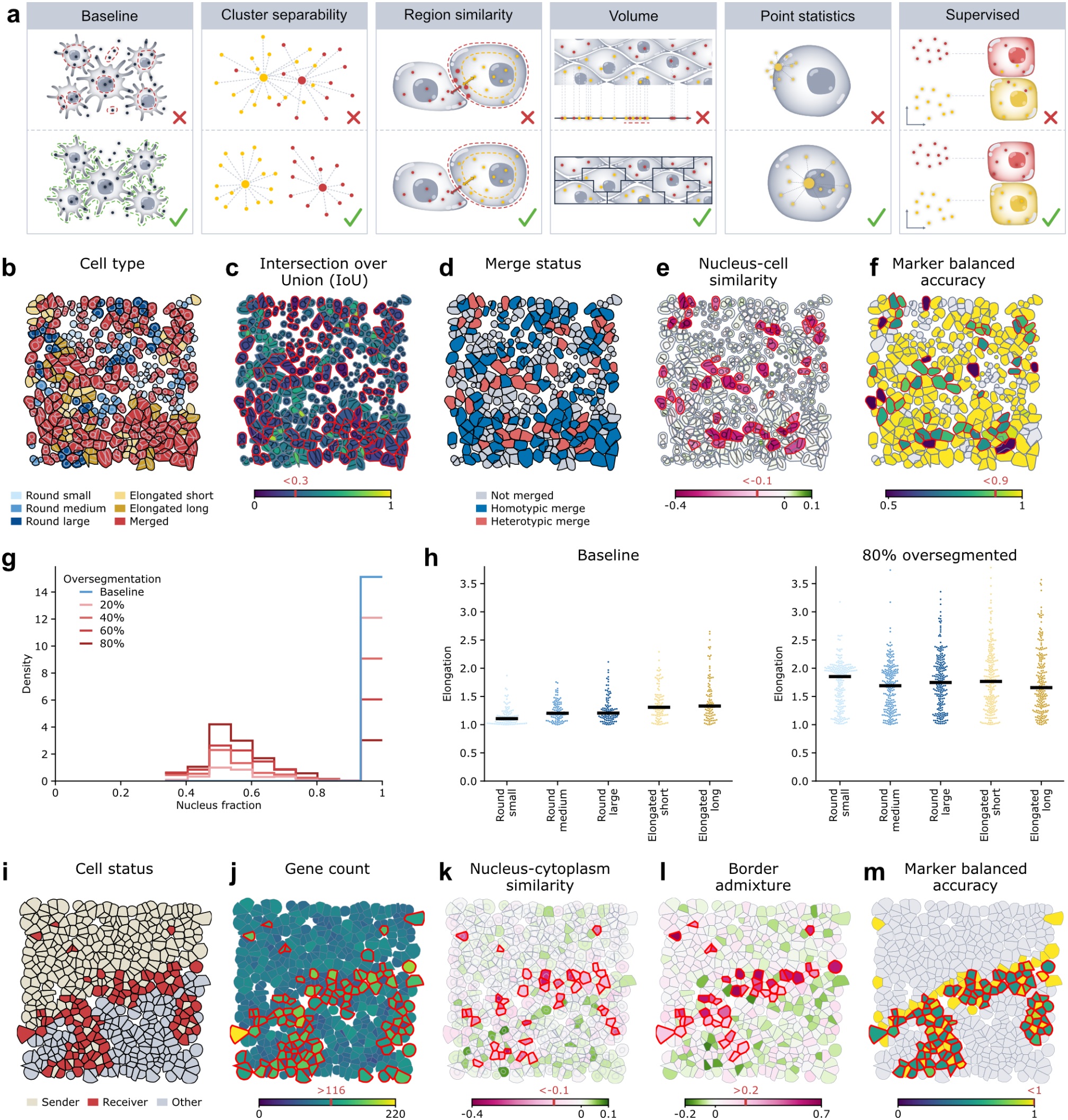
*SegTraQ* modules and their validation on simulated segmentation errors. **a**, *SegTraQ* groups its metrics into six modules: baseline, cluster separability, region similarity, volume, point statistics and supervised. **b**, A simulation of undersegmentation, using five cell types with distinct morphologies, in which 60% of cells were merged with a neighbor. Cells colored by their true (simulated) cell type. **c**, The intersection over union (IoU) between nucleus and cell. Red outlines mark cells below the threshold shown on the color bar. **d**, Ground-truth merge status from the simulation. Cells are colored by whether they were merged with a cell of the same type (homotypic merge), merged with a cell of a different type (heterotypic merge) or not merged. **e**, The null-corrected nucleus–cell similarity metric. Red outlines mark cells below the threshold shown on the color bar with *p <* 0.05. **f**, The marker balanced accuracy metric. Red outlines mark cells below the threshold shown on the color bar. **g**, The nucleus fraction metric in the unperturbed simulation and after splitting 20–80% of cells. **h**, The cell elongation metric summarized per simulated cell type before (left) and after splitting 80% of cells (right). Black lines indicate the median. **i**, Simulation of transcript leakage. Cells colored by their true status: sender, receiver (received leaked transcripts) or other. **j**, Number of detected genes per cell. Red outlines mark cells above the threshold shown on the color bar. **k**, The null-corrected nucleus–cytoplasm similarity metric. Red outlines mark cells below the threshold shown on the color bar with *p <* 0.05. **l**, The null-corrected border admixture score metric. Red outlines mark cells above the threshold shown on the color bar with *p <* 0.05. **m**, The marker balanced accuracy metric. Red outlines mark cells below the threshold shown on the color bar. Grey cells have no neighbor of another transferred cell type, so their marker balanced accuracy is undefined. Strongly contaminated receivers can be assigned the sender type by label transfer. Thresholds were set manually for illustration.

Together, these modules assess complementary aspects of segmentation quality at the level of samples, cell types, cells, genes and subcellular regions.

### *SegTraQ* metrics capture common segmentation errors in a simulation study

We aimed to assess the performance of *SegTraQ* in detecting several kinds of segmentation errors, including undersegmentation, oversegmentation and transcript leakage. We used the spatial transcriptomics simulator *STPuppeteer* [32] (Methods) to generate simulated data with known cell boundaries, transcript assignments and cell type identities. To simulate segmentation errors, we systematically perturbed the simulations.

We simulated undersegmentation in two ways: by removing cells, and by merging adjacent cell polygons (Fig. 1b; Extended Data Fig. 1). Cell removal increased the percentage of unassigned transcripts (Extended Data Fig. 2). Matching each cell to a nucleus enabled us to compute cell-specific metrics such as the intersection over union (IoU) between nucleus and cell, which decreased for merged cells (Fig. 1c).

Merged cells can be of the same cell type (homotypic merge) or of different cell types (heterotypic merge; Fig. 1d). *SegTraQ* detected heterotypic merges from the spatial data alone through a lower nucleus–cell similarity or, with the unperturbed simulation as reference, through a lower marker balanced accuracy, which measures whether a cell expresses the markers of its own cell type and lacks those of neighboring cell types (Fig. 1e,f).

We next simulated oversegmentation by randomly splitting cell polygons (Extended Data Fig. 1). In the unperturbed data, each nucleus was fully contained in its matched cell, which was not the case for split cells. The fraction of the nucleus area covered by the matched cell, which we call nucleus fraction, therefore decreased with increasing oversegmentation (Fig. 1g). Splitting cells also affected morphological metrics such as cell elongation (Fig. 1h).

To simulate transcript leakage, we displaced transcripts from sender cells into their surroundings while retaining the original cell boundaries (Extended Data Fig. 3a). Receiver cells that neighbored senders detected more genes (Fig. 1i,j). Region similarity metrics detected this leakage through lower nucleus–cytoplasm similarity and higher border admixture (Fig. 1k,l; Extended Data Fig. 3b). The marker balanced accuracy also decreased in these receivers (Fig. 1m), and the contamination strength (the fraction of a cell’s transcripts from markers of neighboring cell types) showed that contamination was directed from sender to receiver cell types (Extended Data Fig. 3c).

As a final scenario, we simulated mixing of expression profiles between cell types, independent of spatial location, as occurs when transcripts originate from cells above or below in the section rather than from neighbors. Mixing reduced the separation of cell types and mainly affected cluster separability and supervised metrics (Extended Data Fig. 5).

To summarize, the simulations with *STPuppeteer* show that *SegTraQ* metrics detect common segmentation errors and capture complementary aspects of segmentation quality (Extended Data Fig. 6). Rather than a single quality measure, a combination of different metrics can detect different types of segmentation errors affecting morphological representation and transcript assignment.

### *SegTraQ* quantifies segmentation quality in tissues with vertical cell overlap

In tissue sections several micrometers thick, cells can lie above one another, and their transcripts then intermix in projections onto the *x*–*y* plane. The volume module assesses how well segmentation methods resolve such overlap. While the simulations enabled controlled validation of most *SegTraQ* metrics, they do not reproduce three-dimensional tissue architecture. We therefore validated the volume metrics on a Xenium mouse brain dataset profiled with a 248-gene panel, which contains a tissue fold that Tiesmeyer et al. previously characterized as a region of vertical overlap with *ovrlpy* [15] (Fig. 2a). We segmented the data with *Proseg* [26], which segments cells across discrete *z* layers, and transferred cell types from a single-cell RNA sequencing reference.

**Fig. 2.**
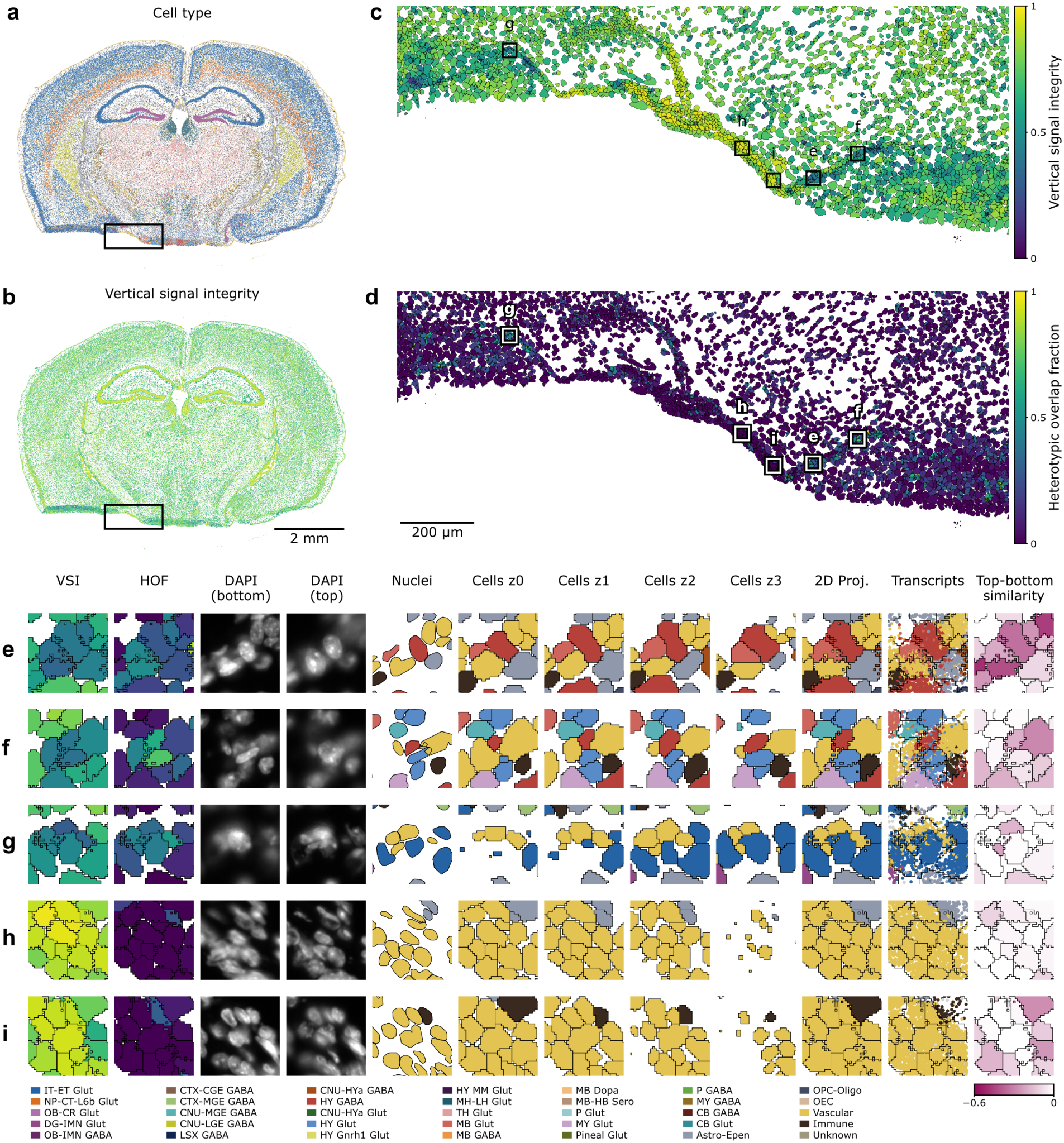
*SegTraQ*’s volume metrics characterize vertical cell overlap. **a**, Xenium mouse brain section with cells colored by cell type, transferred from the Allen Brain Cell Atlas whole mouse brain reference. **b**, Mean vertical signal integrity (VSI) per cell; the black rectangle indicates the tissue-fold region previously characterized with *ovrlpy* [15]. **c**,**d**, Magnified tissue-fold region colored by VSI (**c**) and heterotypic overlap fraction (HOF; **d**). **e–i**, Representative regions marked in **c**,**d.** Columns show, from left to right, VSI, HOF, bottom and top DAPI focal planes, Xenium nucleus segmentation, *Proseg* segmentation masks for *z* layers 0–3, their two-dimensional projection with assigned transcripts colored by transferred cell type, and null-corrected top–bottom similarity.

The volume module comprises three metrics; the vertical signal integrity from *ovrlpy*, the heterotypic overlap fraction and the top–bottom similarity. The vertical signal integrity is computed independently of the segmentation and is low where transcript neighborhoods in the upper and lower part of the tissue section differ in composition, which indicates vertical overlap of cells. Averaged per cell, it shows whether the cell’s transcripts come from such a region. As in Tiesmeyer et al. [15], vertical signal integrity was low in the tissue fold (Fig. 2b,c). For segmentations that return cell boundaries for several *z* layers, as *Proseg* does, the heterotypic overlap fraction measures how much each cell overlaps with cells of a different type in other *z* layers. The metric was higher within the tissue fold than outside it (Fig. 2d–i), indicating that *Proseg* separated some of the vertically overlapping signals into distinct cells across depth. When neither cell boundaries for several *z* layers nor a single-cell RNA sequencing reference are available, the top–bottom similarity quantifies unresolved overlap from the assigned transcripts alone. It compares the expression profiles of the top and bottom 30% of a cell’s transcripts along the *z* axis. In regions of low vertical signal integrity, top–bottom similarity differed between two groups of cells. Cells with a high heterotypic overlap fraction had higher top–bottom similarity than cells with a low one (Fig. 2e–i, last column; Extended Data Fig. 7a). Thus, separating overlapping cells across *z* layers yielded cells whose transcripts are more consistent across depth.

To assess whether *SegTraQ* metrics respond to mixing across depth, we projected the *Proseg* cell boundaries into two dimensions and reassigned transcripts to them by spatial overlap. We reassigned either only the transcripts that *Proseg* had assigned to a cell or all transcripts. Although the two projections had opposite effects on the number of assigned transcripts (Extended Data Fig. 7b), top–bottom similarity was lower in both than in the three-dimensional segmentation (Extended Data Fig. 7c,d) and decreased more strongly with decreasing vertical signal integrity (Extended Data Fig. 7e). Supervised metrics confirmed these results: both projections had lower marker balanced accuracy, higher contamination strength and higher robust cell type decomposition (RCTD)-based contamination [33] (Extended Data Fig. 7f–h).

Together, these results show that the volume metrics detect unresolved vertical overlap of cells and indicate that three-dimensional segmentation improves transcript assignment.

### *SegTraQ* enables the identification of low-quality samples

*SegTraQ* can be used to assess the quality of individual samples in multi-sample datasets. To demonstrate this, we analyzed a publicly available tissue microarray (TMA) comprising 18 lung adenocarcinoma cores profiled using CosMx with a 1000-plex gene panel by Ozirmak Lermi et al. [34] (Extended Data Fig. 8a). As the dataset contains no nucleus boundaries, we computed all *SegTraQ* metrics that do not require nuclei, and assessed the transcript coverage and expression purity of each of the 36 fields of view (FOVs, two per core).

Cell counts ranged from 642 to 1,945 per FOV and were negatively correlated with the percentage of unassigned transcripts, which ranged from 10% to 57% (Extended Data Fig. 8b). The six FOVs in the first row of the TMA (FOVs 1–6) showed a low median DAPI intensity (median of the per-cell mean DAPI intensities) and a high percentage of unassigned transcripts (Fig. 3a), but a similar number of transcripts per cell as the other FOVs. This suggests that weak DAPI staining led to undersegmentation, with cells missed by the segmentation and their transcripts left unassigned.

**Fig. 3.**
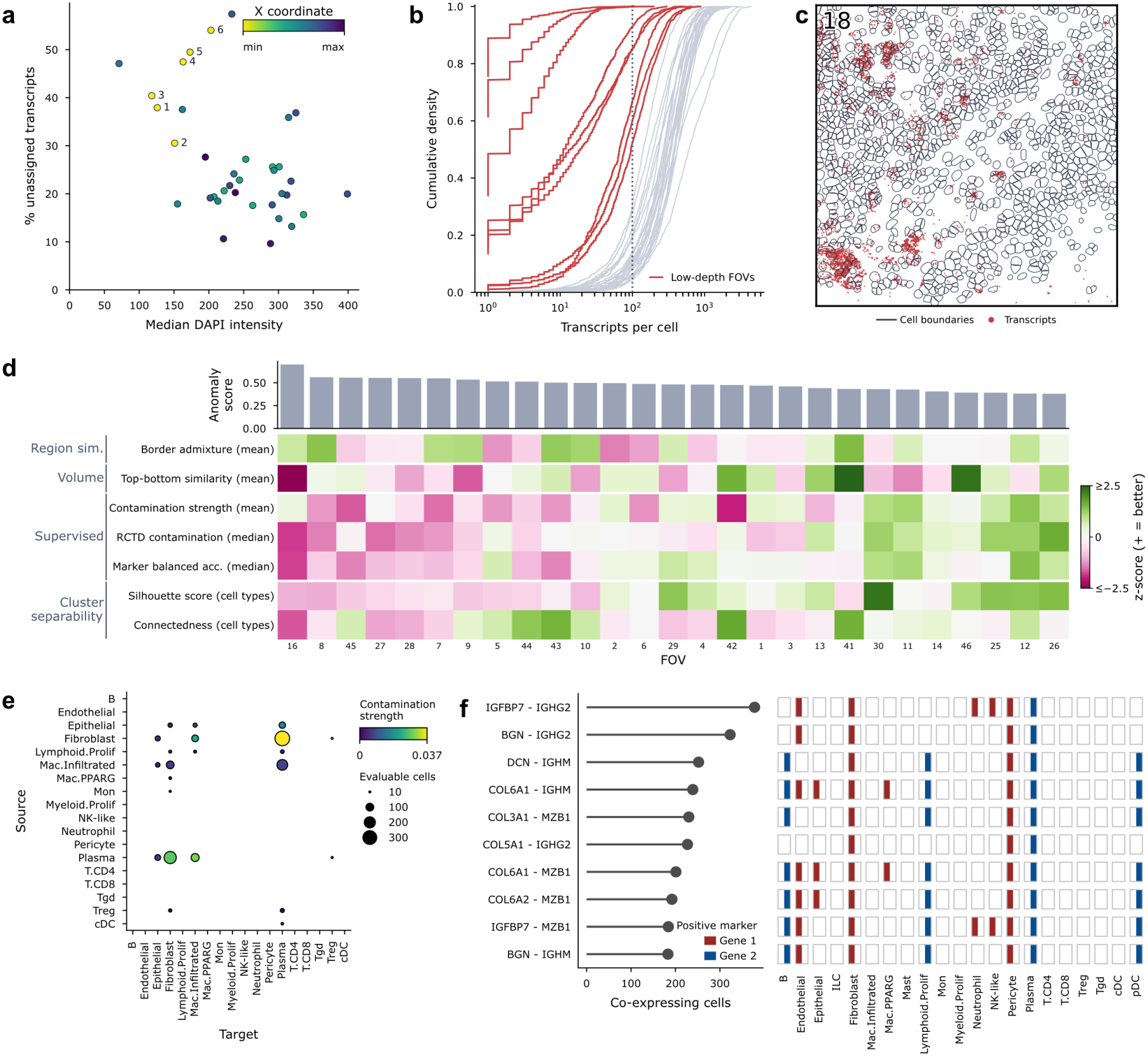
*SegTraQ* identifies low-quality samples in a CosMx tissue microarray (TMA). **a**, Median DAPI intensity and percentage of unassigned transcripts per field of view (FOV), colored by the *x* coordinate of the FOV on the TMA. FOVs 1–6 are labeled. **b**, Cumulative distribution of transcripts per cell for each FOV. FOVs with a median below 100 transcripts per cell (dotted line) are shown in red; they were classified as low-depth and excluded from the analyses in **d. c**, Cell boundaries and transcripts (red) of the low-depth FOV 18. **d**, Direction-corrected robust *z*-scores of *SegTraQ* metrics, grouped by module, for the FOVs that passed the depth filter. Positive values indicate better quality than the median FOV. FOVs are ordered by the isolation forest anomaly score (bars; Methods). **e**, Contamination strength from source cell types (rows) into target cell types (columns) in FOV 45. Color shows the contamination strength and size the number of evaluable target cells. **f**, Left, the ten gene pairs with the most co-expressing cells in FOV 45, among pairs with a Benjamini–Hochberg-adjusted *p <* 0.05 and an odds ratio above 1 in the mutually exclusive co-expression analysis. Right, cell types for which the first (red) and second (blue) gene of each pair are positive markers.

Next, we investigated the number of transcripts per cell for each FOV. We found nine FOVs with a median transcript count below 100 (Fig. 3b,c). These transcript detection issues affected FOVs with consecutive IDs, suggesting either a temporary failure of the instrument or issues in sample preparation (Extended Data Fig. 8c). Since these effects are due to issues with data quality, and not segmentation, we excluded those FOVs from further quality assessment.

For the remaining FOVs, we computed the *SegTraQ* metrics of expression purity, namely the border admixture score, the top–bottom similarity, the supervised metrics and the cluster separability metrics, and transformed them into robust *z*-scores (Fig. 3d). To determine outliers, we used an isolation forest to compute an anomaly score for each FOV. The anomaly scores ranked FOVs from those that scored low on most expression purity metrics, for example FOVs 16 and 27, to FOVs that scored low on only one or two (11, 12; Fig. 3d). The metrics capture different aspects of expression purity. For example, contamination that affects the whole cell rather than its border lowers the contamination strength but not the border admixture score. Conversely, the contamination strength only evaluates the marker genes of the reference and can miss contamination that the border admixture score detects.

To better understand the source of low expression purity, we selected FOV 45 for further investigation, which scored low for most metrics. We quantified the contamination strength between cell types and observed contamination between fibroblasts and plasma cells, the two most abundant cell types in this sample (Fig. 3e). We next computed the mutually exclusive co-expression rate (MECR), which measures how often two genes that are rarely detected together in the reference are detected in the same cell. The most commonly co-expressed gene pairs all contained markers for fibroblasts and plasma cells, respectively (Fig. 3f). Visual inspection further revealed patterns consistent with pronounced transcript leakage between these cell types (Extended Data Fig. 9).

Together, these findings demonstrate how *SegTraQ* can identify samples with low transcript coverage or potential contamination, informing sample exclusion, downstream interpretation and the use of alternative segmentation or transcript correction methods.

### *SegTraQ* guides the choice of a segmentation method

To illustrate how *SegTraQ* can guide the choice of a segmentation method, we applied three transcript-informed methods —*Proseg* [26], *Segger* [28] and *BIDCell* [27]— to a Xenium breast cancer sample profiled with a 280-gene panel [25]. We compared them with the default Xenium segmentation, which expands each nucleus by a fixed distance without using transcript information. The four methods produced visibly different cell shapes (Fig. 4a). *Segger* segmented fewer cells than the other methods, because it removes cells with fewer than 10 transcripts. As this is also the minimum for label transfer in *SegTraQ*, almost all *Segger* cells received a cell type label, whereas 11.6–26.0% of the cells of the other methods remained unlabeled (Fig. 4b).

**Fig. 4.**
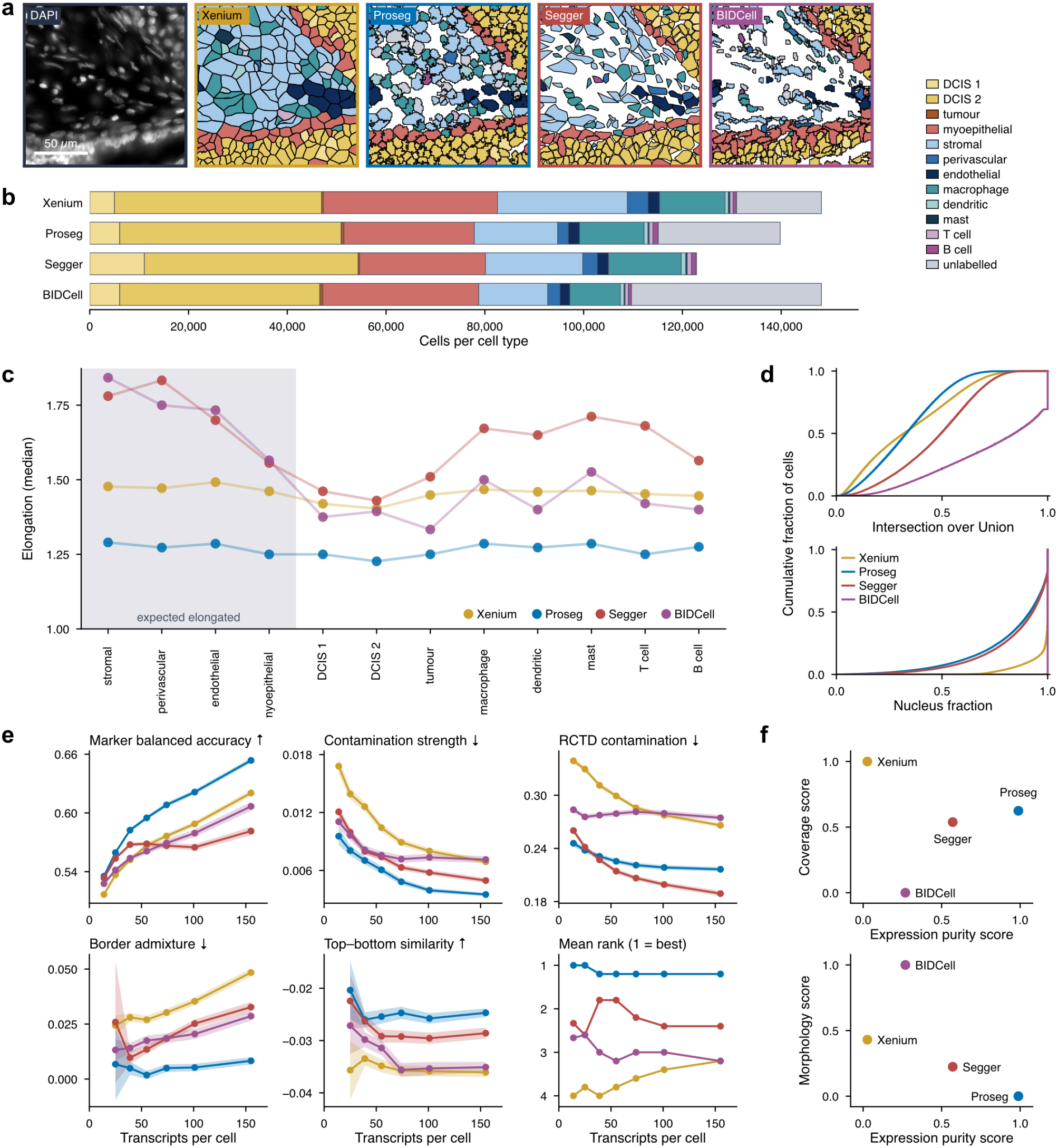
*SegTraQ* reveals trade-offs between segmentation and transcript assignment methods on a Xenium breast cancer dataset. **a**, DAPI stain and segmentation by Xenium nucleus expansion, Proseg, Segger and BIDCell. 150 *×* 150 *µ*m crop, cells are colored by their transferred cell type. **b**, Number of cells per cell type for each method. **c**, Median elongation per cell type. The shaded area marks cell types expected to be elongated. **d**, Cumulative distributions of the intersection over union (IoU) between each cell and its matched nucleus (top) and of the fraction of the nucleus contained within the cell (nucleus fraction, bottom). **e**, Expression purity metrics across octiles of transcripts per cell, pooled across methods (mean *±* 1.96 s.e.m.). Octiles containing less than 30 cells are not shown. Arrows indicate whether higher (*↑*) or lower (*↓*) values are better. The bottom right panel shows the mean rank of each method across the five metrics within each bin (Method). **f**, Coverage (top) and morphology (bottom) scores against expression purity scores.

The transcript-informed methods left more transcripts unassigned than the default Xenium segmentation (8.5–22.0% as opposed to 1.2%), most of all *BIDCell*, which produced the cells with the smallest cell area (Extended Data Table 1; Extended Data Fig. 10a). This loss differed between cell types. In *BIDCell* and *Proseg*, stromal marker genes had the highest percentage of unassigned transcripts (Extended Data Fig. 10b), consistent with the elongated shapes of stromal cells such as fibroblasts [13, 27], whose thin extensions can lie outside the segmented cells.

*BIDCell* produced the cell shapes most consistent with biological expectation, with elongated stromal, vascular and myoepithelial cells and compact epithelial and immune cells (Fig. 4c). This agreement is partly by design, because *BIDCell* uses the expected shape of each cell type in one of its loss functions [27]. *BIDCell* cells also overlapped most with their nuclei (Fig. 4d; Extended Data Table 1). Xenium cells contained nearly their entire nucleus, as expected for nucleus expansion, with small deviations because the exported cell boundaries simplify the segmentation masks [35]. In contrast, *Segger* and *Proseg* cells covered a smaller fraction of the nucleus, because their boundaries derive from the assigned transcripts.

*Proseg* yielded the purest expression profiles. To reduce the dependence of purity metrics on transcript counts, we compared methods within bins of transcripts per cell. Within those, *Proseg* had the best mean rank across the five per-cell purity metrics in every bin, and the default Xenium segmentation had the worst in six of seven bins (Fig. 4e). Averaged over all cells, *Segger* had a slightly lower RCTD contamination than *Proseg* (mean 0.220 vs. 0.226; Extended Data Table 1). (Extended Data Table 1). *Proseg*, the only method that uses the *z* coordinates of transcripts, also had the highest top–bottom similarity, consistent with the volume analysis (Fig. 4e; Extended Data Table 1).

When the metrics were combined into scores for coverage, morphology and expression purity (Methods), no method was best in more than one category (Fig. 4f). The default Xenium segmentation had the highest coverage but the lowest purity, *Proseg* the highest purity but the lowest morphology score, and *BIDCell* the highest morphology but the lowest coverage score. On this dataset, *Proseg* would therefore be preferable for expression-based analyses such as cell typing and *BIDCell* for analyses of cell shape, with *Segger* as a compromise between the two.

To summarize, these results show how *SegTraQ* resolves segmentation quality into complementary aspects. Because methods may rank differently in other tissues or with other gene panels, *SegTraQ* enables users to select the segmentation best suited to their own data and downstream question.

### *SegTraQ* extends to sequencing-based spatial transcriptomics

To demonstrate that *SegTraQ* is not limited to imaging-based platforms, we applied it to a Visium HD human ovarian cancer sample profiled with a whole-transcriptome probe set targeting 18,132 genes [36]. Visium HD records transcript counts in 2 µm × 2 µm bins rather than as individual molecules. We compared the default Visium HD segmentation, which expands nuclei segmented in the hematoxylin and eosin (H&E) image, with *Proseg* [26]. For the default segmentation, *SegTraQ* converts each count into one transcript at the centroid of its bin and assigns it to the cell whose boundary contains that centroid (Fig. 5a). *Proseg*, which runs in two dimensions for Visium HD data, instead assigns each count individually, so counts from one bin can belong to different cells, although their positions within the bin are unknown. All metrics except the depth-dependent volume metrics can then be computed as for imaging-based data.

**Fig. 5.**
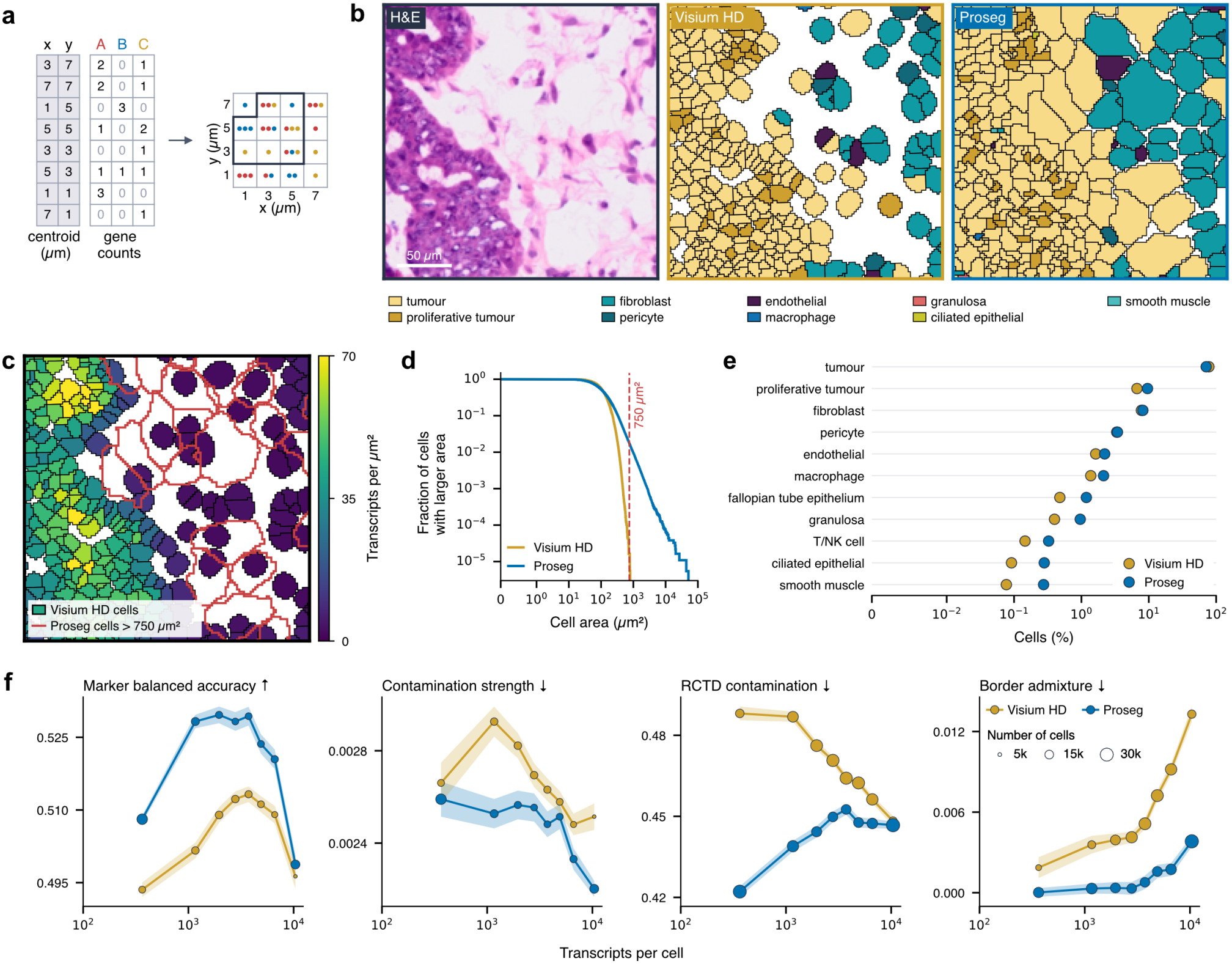
*SegTraQ* is applicable to sequencing-based spatial transcriptomics data. Visium HD human ovarian cancer sample segmented with the default Visium HD cell segmentation and *Proseg*. **a**, Schematic of bins_to_transcripts. Each count in the bin by gene matrix becomes one transcript at the bin centroid. Transcripts are assigned to the cell whose boundary contains the bin centroid or remain unassigned. **b**, H&E stain, Visium HD default segmentation, and *Proseg* segmentation on a 250 *×* 250 *µ*m crop. Cell boundaries are colored by their transferred cell type. **c**, Default-segmentation cells colored by transcript density, with *Proseg* cells larger than 750 *µ*m^2^ plotted on top. **d**, Fraction of cells with an area larger than a given value; the dashed line marks 750 *µ*m^2^. **e**, Percentage of cells per cell type. **f**, Expression purity metrics across octiles of transcripts per cell, defined on the cells of both methods pooled (mean *±* 1.96 s.e.m.; bins with at least 30 evaluable cells). Arrows indicate whether higher (*↑*) or lower (*↓*) values are better.

*Proseg* assigned almost all transcripts but produced very large cells (Fig. 5b; Extended Data Table 2). It left 0.7% of the transcripts unassigned, compared with 15.3% for the default segmentation. Median cell areas were similar, but 1.77% of the *Proseg* cells were larger than 750 µm^2^, as opposed to only three cells with the default segmentation. The majority of these large cells lay in sparse tissue regions (Fig. 5c,d). Both segmentations contained the same number of cells but differed in cell type composition. *Proseg* labeled fewer cells as tumor cells and more as rare cell types, such as T cells, natural killer cells, or granulosa cells (Fig. 5e).

As for the previous dataset, cells segmented with *Proseg* had purer expression profiles. Within bins of transcripts per cell, *Proseg* had lower contamination strength and border admixture, and higher marker balanced accuracy and lower RCTD contamination in all but the bin with the most transcripts, where the two were similar (Fig. 5f). *Proseg* also yielded more separated cell types, as quantified by silhouette score and connectedness (Extended Data Table 2).

Both segmentations pointed to the same sources of contamination. Contamination strength was highest from endothelial cells into pericytes and fibroblasts (Extended Data Fig. 11a). Among pairs of marker genes that were rarely detected together in the single-cell RNA sequencing reference, the pairs most often co-detected in a cell were nearly identical for both segmentations, comprising markers of these vascular cell types combined with markers of immune, granulosa or proliferative tumor cells (Extended Data Fig. 11b).

Together, these results show that *SegTraQ* can be applied to sequencing-based data by converting spatial bins into transcripts. In this sample, *Proseg* improved coverage and expression purity over the default segmentation, at the cost of implausibly large cells in regions of low transcript density.

## Discussion

Our results showed that different segmentation errors can be detected by different quality metrics and that gains in one aspect of quality can come at the cost of another. *SegTraQ* addresses this with complementary metrics in six modules. In data simulated with *STPuppeteer* [32], our metrics flagged undersegmentation, oversegmentation and transcript leakage, and in Xenium data, volume metrics detected unresolved vertical overlap of cells. We then used *SegTraQ* for two common quality assessment tasks: identifying low-quality samples and comparing segmentation methods in both imaging-based and sequencing-based spatial transcriptomics data. *SegTraQ* identified CosMx samples with low transcript detection or contamination between cells. Among four segmentations of a Xenium sample, a different method performed best in each of coverage, morphology and expression purity, consistent with trade-offs between these aspects in a recent benchmark [37]. Finally, all metrics except the volume metrics applied to Visium HD data, which lack vertical information.

*SegTraQ* has been inspired by prior work of others. Authors of several transcript-informed segmentation methods developed metrics to evaluate their results [24, 26–28, 38], in particular *BIDCell* with its own evaluation framework *CellSPA* [27]. *ovrlpy* introduced a metric to detect vertical overlap of cells [15], and *troutpy* [39] characterizes transcripts not assigned to cells. Other tools, including *SpatialQM* [40], *SpaceTrooper* [41] and *SpotSweeper* [42], address technical data quality more broadly, and some of them include segmentation as one aspect. *SegTraQ* adapts and extends these ideas and integrates selected metrics in a single Python package that works on data stored in the common, vendor-agnostic *SpatialData* format [30].

All *SegTraQ* metrics are proxies for segmentation quality, and some can also reflect biology, for example intermediate cell states or the subcellular localization of transcripts. Supervised metrics in addition depend on a single-cell reference, which may not be available to begin with, may have technical biases of their own and differ from the spatial data in cell type composition and gene coverage. *SegTraQ* therefore includes many reference-free metrics and covers several aspects of quality to better distinguish segmentation errors from biological effects.

*SegTraQ* can be easily integrated into benchmarking pipelines, for example those of Open Problems [43]. With spatial omics technologies becoming multimodal and three-dimensional, we expect new metrics to emerge, which can be incorporated into *SegTraQ*. As the field develops, we encourage developers of segmentation methods to (1) harmonize their outputs in a common spatial format, for example that of *SpatialData* [30], (2) add results to the input data (images, transcripts) rather than modifying them (e.g., by discarding transcripts) and (3) preserve the link between layers (count table, transcripts and segmentation masks) to allow fair comparisons between methods.

In summary, *SegTraQ* quantifies segmentation quality from complementary perspectives and can be used to identify low-quality samples, to compare segmentation methods and to guide the development of new ones.

## Methods

We first define the metrics implemented in *SegTraQ*, grouped by module, and then describe the simulations, datasets and analyses.

### Notation and conventions

*SegTraQ* operates on a *SpatialData* object [30] that holds transcript coordinates, cell shapes, optionally nucleus shapes, and a cell-by-gene count table. Supplementary Table 1 lists the *SegTraQ* function and output key of each metric.

Cells are indexed by *i* = 1, …, *N* and genes of the panel by *g* = 1, …, *G*. The shape of cell *i* is *C*_*i*_ *⊂* ℝ^2^, a polygon or, if the segmentation assigns several disconnected parts to one cell, a multipolygon. |*C*_*i*_| denotes its area and *∂C*_*i*_ its boundary. Coordinates are in micrometers. Each transcript *k* has coordinates ***t***_*k*_ *∈* ℝ^2^, a gene label and the identifier of the cell to which the segmentation assigned it. We distinguish transcripts *assigned to* cell *i*, by this identifier, from transcripts *located in* a region, by a point-in-polygon test. The two sets differ when a segmentation method assigns transcripts independently of the cell polygons or when polygons overlap. Transcripts not assigned to any cell are excluded from all metrics except the percentage of unassigned transcripts and the vertical signal integrity map, which uses all transcripts.

For a set of transcripts *T*, ***x***(*T*) = (*x*_1_(*T*), …, *x*_*G*_(*T*)) denotes its count vector, where *x*_*g*_(*T*) is the number of transcripts in T of gene *g*. We write ***x***_*i*_ for the count vector of all transcripts assigned to cell *i*, with entries *x*_*ig*_ and total *n*_*i*_ =Σ _*g*_ *x*_*ig*_. Cell type labels *c*_*i*_ *∈* C are provided by the user or obtained by label transfer (see supervised module). By default, mitochondrial and ribosomal protein genes, whose names start with `MT-, RPL` or `RPS`, are excluded. Cells for which a metric cannot be evaluated receive a missing value (NA). The natural logarithm is denoted by ln.

### Baseline module

At the sample level, *SegTraQ* reports the number of cells, the number of transcripts, the number of detected genes and the percentage of transcripts not assigned to any cell, both over all transcripts and separately for each gene. For each cell, it reports the number of assigned transcripts *n*_*i*_, the number of detected genes Σ_*g*_ **1**(*x*_*ig*_ *>* 0), the mean number of transcripts per detected gene and the transcript density *n*_*i*_*/*|*C*_*i*_|.

Morphological features are computed with *shapely* [44]. The centroid of cell *i* is the mean position of all points in *C*_*i*_ (area-weighted centroid). The perimeter *P*_*i*_ is the length of *∂C*_*i*_. For a multipolygon, area and perimeter are summed over all parts, and the number of polygons is the number of parts. The circularity is 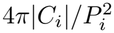, which lies in [0, 1] and equals 1 for a disc, and the compactness is 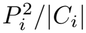. Let *H*_*i*_ be the convex hull of *C*_*i*_, taken over all parts of a multipolygon. The solidity is |*C*_*i*_|*/*|*H*_*i*_| and the convexity is the perimeter of *H*_*i*_ divided by *P*_*i*_. In degenerate cases where a division by zero would arise, such as for a polygon with no area, we set these four metrics to `NA`. Elongation and eccentricity are derived from the minimum-area rectangle that encloses *H*_*i*_ (*shapely* `minimum_rotated_rectangle`). With side lengths *L*_*i*_ ≥ *W*_*i*_, the elongation is *L*_*i*_*/W*_*i*_ and the eccentricity is 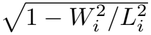. Both receive NA if *H*_*i*_ has zero area.

### Region similarity module

The region similarity module compares the transcripts of a cell with those of its nucleus, the nuclear and cytoplasmic parts of a cell with each other, and the border of a cell with its center and its neighboring cells.

### Nucleus matching

For each cell, *SegTraQ* considers all nuclei *N*_*j*_ whose intersection with *C*_*i*_ has an area larger than a user-defined minimum (default 0). For each such pair, it computes the intersection over union (IoU), also known as the Jaccard index, as |*C*_*i*_ ∩ *N*_*j*_|*/*|*C*_*i*_ *∪ N*_*j*_| and the nucleus fraction as |*C*_*i*_ ∩ *N*_*j*_|*/*|*N*_*j*_|. By default, the nucleus with the largest nucleus fraction is matched to the cell; the IoU can be used instead. A nucleus matched to several cells is kept only for the cell with the highest score. *SegTraQ* reports the IoU and the nucleus fraction of the matched pair. We write *N*_*i*_ for the nucleus matched to cell *i*. Cells without a matched nucleus receive NA for all nucleus-based metrics.

### Gene expression similarity and permutation test

For the count vectors ***x***(*T*) and ***x***(*T*′) of the transcripts in two regions, *SegTraQ* transforms each count vector ***x*** as

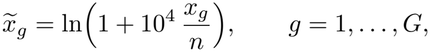

where *n* = Σ_*g*_ *x*_*g*_ is the total count of the region, and computes the similarity *s* as the Pearson correlation between 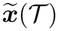 and 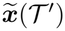. For runtime reasons, we implemented this as the cosine similarity of the two vectors after subtracting their means over genes, which is mathematically equivalent. The similarity is computed only if each count vector contains at least 10 transcripts and at least 5 genes are detected in the two regions combined.

To obtain a null distribution, *SegTraQ* pools the transcripts of both regions and randomly reallocates them to the two regions while keeping both totals fixed (multivariate hypergeometric sampling), *B* = 200 times by default. When the two regions share transcripts, the null keeps the number of shared transcripts and the numbers of transcripts unique to each count vector, and reallocates gene labels over their union. With 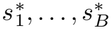 the similarities of the null pairs, *SegTraQ* reports the null-corrected similarity 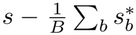 and the lower-tail permutation *p*-value [45]

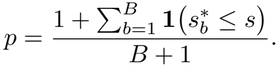

### Nucleus–cell similarity

The nucleus–cell similarity compares ***x***_*i*_ with the count vector of all transcripts that are assigned to any cell and located in *N*_*i*_. Transcripts that are assigned to cell *i* and located in *N*_*i*_ belong to both count vectors.

### Nucleus–cytoplasm similarity

Among the transcripts assigned to cell *i* and located in *C*_*i*_, the nucleus–cytoplasm similarity compares those located in *N*_*i*_ with the remaining ones.

### Border admixture score

For each cell, *SegTraQ* defines the equivalent radius 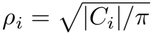. The border region 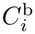 is the part of *C*_*i*_ that is removed by an inward buffer of 0.2 *ρ*_*i*_, and the center region 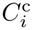 is *C*_*i*_ after an inward buffer of (0.2 + 0.1) *ρ*_*i*_. The gap between the two regions is not used. Let 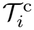 and 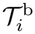 denote the transcripts assigned to cell *i* in its center and border region. Neighbors of cell *i* are the cells whose shapes lie within a distance 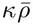 of *C*_*i*_, where 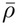 is the median equivalent radius over all cells and *κ* = 1 by default, and *T*_*i*_^n^ denotes the transcripts assigned to these neighbors. The center, border and neighborhood count vectors are 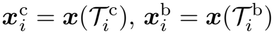 and 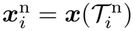 Let *G*_*i*_ be the set of genes detected in at least one of the three count vectors. *SegTraQ* converts each count vector into proportions,

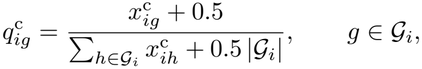

and analogously 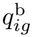 and 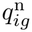. It then fits the border proportions as a mixture 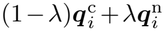 by least squares, with the mixture weight clipped to [0, 1],

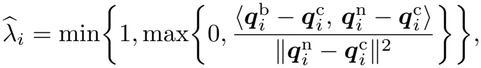

with 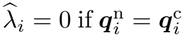. The admixture score is the relative reduction of the squared error when the neighborhood is added,

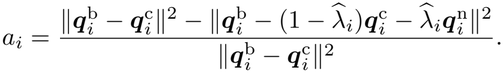

The score is computed only if *G*_*i*_ contains at least 5 genes and each of the three count vectors contains at least 10 transcripts. It is NA if the denominator is 0.

For the null distribution, *SegTraQ* pools the center and border transcripts and randomly reallocates them between center and border while keeping both totals fixed, *B* = 200 times by default. The neighborhood count vector is kept fixed. With 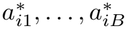 the scores of the null draws, *SegTraQ* reports the null-corrected score 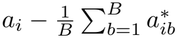 and the upper-tail permutation *p*-value 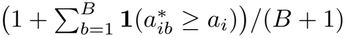.

### Volume module

The volume module uses the transcript depth coordinate *z*_*k*_ or cell shapes defined in several *z*-layers.

#### Top–bottom similarity

By default, *SegTraQ* first corrects for a global tilt of the tissue section. It fits the plane *z*_*k*_ = *β*_0_ +*β*_1_*t*_*k*1_ +*β*_2_*t*_*k*2_ +*e*_*k*_ by least squares to up to 10^6^ randomly selected transcripts and uses the residuals of all transcripts as tilt-corrected depth. For each cell, the transcripts assigned to it are split by the within-cell depth quantiles *Q*_*i*_(*τ*) and *Q*_*i*_(1 − *τ*), with *τ* = 0.3 by default: transcripts with depth at most *Q*_*i*_(*τ*) form the bottom count vector and those with depth at least *Q*_*i*_(1 − *τ*) form the top count vector. The top–bottom similarity is the null-corrected similarity between the two count vectors with its permutation *p*-value, as defined in the region similarity section.

#### Heterotypic overlap fraction

This metric requires cell shapes for several *z*-layers. Let 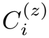 be the shape of cell *i* in layer *z. SegTraQ* represents each cell by its shape in the layer where it has the largest area, 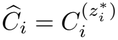 with 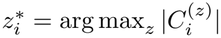 Let *J* (*i*) be the set of shapes 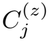 with 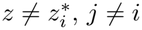 and 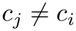. The heterotypic overlap fraction is

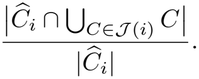

It is 0 if no shape in *J* (*i*) overlaps *Ĉ*_*i*_ and NA if | *Ĉ*_*i*_| = 0. By default, cells without a cell type label are treated as an additional cell type; alternatively, they can be excluded.

#### Vertical signal integrity

*SegTraQ* uses *ovrlpy* [15] to compute a map of vertical signal integrity. At each position of a 1 µm grid, the map measures the similarity between the transcript compositions of the upper and lower part of the tissue section within the neighborhood of that position. For each cell, *SegTraQ* uses *ovrlpy* to evaluate the map at the distinct grid positions of the transcripts assigned to the cell and reports the mean.

### Point statistics module

The point statistics module describes the positions of the transcripts assigned to a cell relative to its shape. Related features of transcript localization are implemented in *Bento* [46]. Each metric can be restricted to a gene or gene set and to cells of given cell types; by default, all genes and all cells are used.

#### Transcript compartments

For each cell, *SegTraQ* reports the percentages of its assigned transcripts that are located outside *C*_*i*_, in *C*_*i*_ ∩ *N*_*i*_, and in *C*_*i*_ \ *N*_*i*_. For cells without a matched nucleus, the percentage in *C*_*i*_ ∩ *N*_*i*_ is 0.

#### Centroid offset

Let 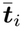 be the mean coordinate of the transcripts assigned to cell *i* and ***m***_*i*_ the centroid of *C*_*i*_ or, optionally, of *N*_*i*_. The centroid offset is

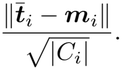

Optionally, only transcripts located in *C*_*i*_ are used.

#### Distance to membrane

For each transcript assigned to cell *i, SegTraQ* computes the distance *d*_*k*_ to *∂C*_*i*_ or, optionally, to *∂N*_*i*_. By default, distances are signed: positive for transcripts inside the shape and negative for transcripts outside. The distance to membrane is the mean of *d*_*k*_ over the transcripts of the cell, divided by 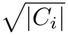. Optionally, only transcripts located in *C*_*i*_ are used.

#### Membrane-distance skewness

For the transcripts assigned to cell *i* and located in *C*_*i*_, *SegTraQ* computes the unsigned distances to *∂C*_*i*_ and reports their adjusted Fisher–Pearson sample skewness [47]. Cells with fewer than 5 such transcripts receive `NA;` cells in which all distances are equal receive 0.

### Cluster separability module

#### Preprocessing and clustering

Cells without any assigned transcripts are removed. Counts are scaled to the median total count per cell and transformed with ln(1 + *x*) using *scanpy* [48]. Principal component analysis (50 components) uses all genes or, for panels of more than 8,000 genes, the 2,000 most highly variable genes. A *k*-nearest-neighbor graph (*k* = 15) is computed in principal component space, and clusters are obtained with the Leiden algorithm [49] (two iterations; resolution 0.2 by default).

#### Silhouette score

The silhouette score [50] is the mean silhouette coefficient over cells, computed with the Euclidean distance in principal component space. The labels are either given cell type labels, in which case cells without a label are excluded, or the Leiden clusters of all cells. Users can run clustering at multiple resolutions; in this case, the maximum over resolutions is reported.

#### Connectedness

For cell *i* with label *ℓ*_*i*_, let *N*(*i*) be its labeled neighbors in the nearest-neighbor graph of all cells and

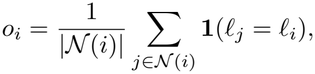

or, optionally, the same fraction weighted by the edge weights of the graph. *SegTraQ* averages *o*_*i*_ within each cluster and then over the *K* clusters with at least 10 cells, which gives *O*. Under random labels, a cell in cluster *k* of size *n*_*k*_ is expected to score (*n*_*k*_ − 1)*/*(*n* − 1), where *n* is the number of labeled cells. With *E* the mean of these expected values over the same *K* clusters, the connectedness is (*O* − *E*)*/*(1 − *E*). It is 1 if all neighbors share the label of the cell, about 0 for random labels and NA if fewer than two clusters have at least 10 cells.

### Supervised module

#### Label transfer

*SegTraQ* transfers cell type labels from an annotated single-cell RNA sequencing reference. Cells with at least 10 transcripts and at least 5 detected genes are labeled; no upper limit is applied by default, and the remaining cells receive `NA`. Reference and spatial counts are scaled to 10^4^ per cell and transformed with ln(1 + *x*). *SegTraQ* computes the mean transformed count vector of each reference cell type over the genes shared by both datasets or, for panels of more than 8,000 genes, over the 2,000 most highly variable reference genes among them. Each cell receives the cell type whose mean transformed count vector has the largest Pearson correlation with the cell’s transformed count vector.

#### Marker genes

Markers can be provided by the user or derived from the reference. *SegTraQ* uses reference cell types with at least 10 cells and, for each ordered pair of cell types (*c, c*′), calls genes up-regulated in *c* relative to *c*′ in one of two ways. In differential expression mode, *SegTraQ* tests each gene with *scanpy*’s `rank_genes_groups` function with a user-defined statistical test; a gene is up-regulated if its Benjamini–Hochberg-adjusted [51] *p*-value is below 0.05 and its log_2_ fold change exceeds 1. In discrimination mode, *SegTraQ* computes for each gene the area under the receiver operating characteristic curve (AUC) for separating cells of type *c* from cells of type *c*′, optionally as a partial AUC [52] with McClish standardization [53] up to a given false positive rate; a gene is up-regulated if its AUC is at least 0.9 and its mean is higher in *c*. In both modes, at most 200 genes are kept per pair, ranked by fold change or by AUC, respectively.

A gene is a positive marker of cell type *c* if it is up-regulated in *c* in at least half of the pairs (*c, c*′) in which any gene is up-regulated, and if it is detected in at least 10% of the reference cells of type *c*. Genes that are positive markers of at least max(2, 0.25 *n*) cell types, where *n* is the number of cell types, are removed from all positive marker lists. A gene is a negative marker of cell type *c* if it is a positive marker of another cell type and is detected in at most 5% of the reference cells of type *c*. In addition, it must be up-regulated relative to *c* in at least one cell type in which it is detected in at least 10% of the cells, and it must not be up-regulated in *c* relative to any cell type. We write 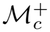 and 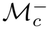 for the positive and negative markers of cell type *c*, restricted to genes of the panel.

#### Spatial neighbors

Marker balanced accuracy and contamination strength use a graph of spatial neighbors. Unless provided by the user, *SegTraQ* computes it as the Delaunay triangulation of the cell centroids with *squidpy* [54]. Let S(*i*) be the spatial neighbors of cell *i*.

#### Marker balanced accuracy

For cell *i*, the positive marker recall is the fraction of positive markers of its cell type that it expresses,

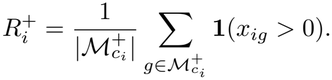

The relevant negative markers 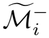 are the genes in 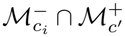 for any cell type *c*′ present in S(*i*); by default, a gene is relevant only if it is detected in at least one neighbor of type *c*′. The negative marker avoidance is

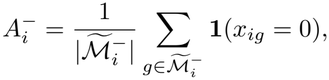

and the marker balanced accuracy is the balanced accuracy [55] of marker detection, 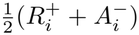. It is NA if the cell type has no positive markers or if the cell has no relevant negative markers. *SegTraQ* also reports the numbers of evaluated positive and negative markers.

#### Contamination strength

For a target cell *i* and a cell type *c*′ present in *S*(*i*), let 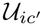 be the genes in 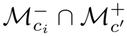 that, by default, are detected in at least one neighbor of type *c*′, and let 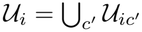. The contamination strength of cell *i* is

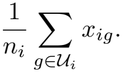

It is `NA` if U_*i*_ is empty or *n*_*i*_ = 0. The directed contamination strength matrix has, for source type *c*′ and target type *c*, the mean of 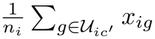 over the cells *i* of type *c* with nonempty 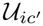 *SegTraQ* also reports the number of these cells.

#### Mutually exclusive co-expression rate

The mutually exclusive co-expression rate is inspired by the metric of the same name by Hartman and Satija [56]. Whereas their rate is the fraction *n*_11_*/*(*n*_11_ +*n*_10_ +*n*_01_) of cells detecting a mutually exclusive gene pair, *SegTraQ* tests each pair for excess co-detection. It requires the reference and marker lists. *SegTraQ* keeps only positive markers detected in at least 25% of the reference cells of their cell type. For each pair of distinct cell types *c* and *c*′, candidate gene pairs {*g, h*} combine a gene 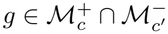 with a gene 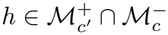. Pairs of genes that are both positive markers of the same cell type are removed. A candidate pair is retained if, across all reference cells, the number of cells detecting both genes is at most 0.75 times the number expected under independence, *N*_*g*_*N*_*h*_*/N*_ref_, where *N*_*g*_ and *N*_*h*_ are the numbers of reference cells detecting genes *g* and *h*, and *N*_ref_ is the number of reference cells.

For each retained pair, *SegTraQ* counts the spatial cells that detect both genes (*n*_11_), only *g* (*n*_10_), only *h* (*n*_01_) or neither (*n*_00_). It reports the odds ratio *n*_11_*n*_00_*/*(*n*_10_*n*_01_), the one-sided *p*-value of Fisher’s exact test for an odds ratio greater than 1 (*SciPy* [57]), the *p*-value adjusted across all pairs with the Benjamini–Hochberg procedure, and the co-expression fraction *n*_11_*/N*.

#### RCTD contamination

*SegTraQ* runs robust cell type decomposition (RCTD) [33] in full mode with the Python implementation *rctd-py* [58], using the raw counts of the annotated reference and of the spatial cells. By default, cells with fewer than 10 transcripts are excluded (`UMI_min` = 10, `UMI_min_sigma` = 100, following Bilous et al. [25]); all other parameters are RCTD defaults. With *w*_*ic*_ ≥ 0 the estimated weight of cell type *c* in cell *i*, the RCTD contamination is

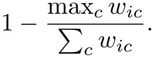

Cells excluded by RCTD, cells whose fit did not converge and cells with invalid or zero total weights receive NA.

### Datasets and processing

We applied *SegTraQ* to simulated data and to four public datasets from three commercial platforms: two imaging-based Xenium datasets (10x Genomics; mouse brain and human breast cancer), an imaging-based CosMx tissue microarray (NanoString; lung adenocarcinoma) and a sequencing-based Visium HD dataset (10x Genomics; ovarian cancer). Each spatial dataset was paired with a public single-cell RNA-sequencing reference of the same tissue type. Accessions are listed under Data availability.

### Software versions and shared settings

All analyses used *SegTraQ* v0.0.9 with default parameters unless stated otherwise. Data were stored as *SpatialData* objects [30]. By default, *SegTraQ* removes control probes (names starting with `NegControlProbe_, antisense_, NegControlCodeword, BLANK_, Blank-, NegPrb, DeprecatedCodeword_, UnassignedCodeword_, Intergenic_Region_` or `DEPRECATED_`) from the transcripts and the count table, and removes transcripts with a quality value below 20 (Phred scale, corresponding to an estimated error probability above 1%). When a single-cell reference was given, cell types were transferred once and the transferred labels were used for the silhouette score, connectedness, the heterotypic overlap fraction, to set the number of *ovrlpy* components, and for the marker-based metrics.

We ran *Proseg* [26] v3.2.0 with default parameters. In its output, *Proseg* stores repositioned transcript coordinates in the columns `x, y` and `z;` we used the original `observed` coordinates instead, so that transcript positions were identical across segmentations. For imaging-based data, we restored the *z* coordinate from the original transcript table by transcript identifier, because *Proseg* clips the observed *z* coordinate. *Proseg* reports one polygon per cell and voxel layer in addition to the projected two-dimensional polygon; we stored each layer as a separate shape element for the heterotypic overlap fraction. Nucleus boundaries were taken from the instrument output.

### Simulated segmentation errors

We simulated data with *STPuppeteer* [32] v0.1.0 in four steps: cell positions, shapes, counts, and transcript locations. First, cell centers were placed on a jittered hexagonal grid on a 200 µm square canvas, and cell types were assigned in spatially contiguous patches. Second, each nucleus was drawn as a polygon centered on its cell center, with an area from a log-normal distribution. Each cell is its nucleus expanded to 1.8 times the nucleus radius and clipped to its Voronoi region, so that neighboring cells do not overlap. Third, counts were drawn from a Gamma–Poisson model built on gene programs. Each cell *i* has an activation *ζ*_*id*_ for each program *d*, drawn from a normal distribution with the mean and standard deviation of its cell type. The expected expression of gene *g* in cell *i* is 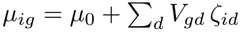, a baseline plus the program activities weighted by the gene’s loadings *V*_*gd*_. From the expected expression, the Poisson expression rate was drawn for each cell and gene from a gamma distribution with mean *µ*_*ig*_ and a coefficient of variation that decreases as *µ*_*ig*_ increases. The count was then drawn from a Poisson distribution with this rate multiplied by the cell’s area relative to the mean cell area of its type. Lastly, each count became one transcript. A transcript was placed uniformly at random inside its cell or, with a set leakage probability, outside the cell at a distance from the cell border drawn from an exponential distribution and capped at a multiple of the cell radius.

#### Baseline and markers

The baseline simulation contained 500 cells of five types, which differed in mean nucleus area and elongation: round small (14 µm^2^, elongation 1), round medium (24 µm^2^, 1), round large (40 µm^2^, 1), elongated short (24 µm^2^, 2) and elongated long (24 µm^2^, 3.5). The panel consists of 300 genes, divided into six 50-gene programs, with loadings drawn from [5, 15]. Each type activated one of the five cell-type-specific programs and the common housekeeping program. Positive markers of a cell type were the genes of its program; negative markers were the genes of the programs of the other cell types. All subsequent perturbations use the baseline count table as reference for label transfer, and for computing markers and reference-based metrics.

#### Morphology perturbations

Starting from the baseline, we perturbed a fraction *f ∈* {0.2, 0.4, 0.6, 0.8} of the cells in one of three ways. For removal, we deleted the polygons of the selected cells. For merging, we paired each selected cell with its nearest neighbor and replaced both polygons by the convex hull of their union. If the two cells had different types, the merged cell took one of their types at random. For splitting, we cut each selected cell by random lines into two or three fragments, each larger than 5% of the cell area. Fragments kept the cell type of the original cell. Nuclei were not changed. After each perturbation, every transcript was reassigned to the polygon that contained it and the count table was rebuilt. We ran *SegTraQ*’s baseline, cluster separability, region similarity, supervised and point statistics modules.

#### Expression profile mixing

To simulate mixed expression profiles, we paired round small with round medium cells and elongated short with elongated long cells; round large cells were not mixed. For each mixing fraction *m ∈* {0, 0.1, 0.2, 0.3, 0.4}, a cell of a paired type was mixed if a uniform random number, drawn once per cell, was below *m*, so that the cells mixed at one value of *m* were also mixed at all larger values. A mixed cell activated its own program at 1 − *ω* and its partner’s program at *ω*, with *ω* drawn from {0.35, 0.5, 0.65, 0.8}. Unmixed cells activated their own program at 1. *SegTraQ* was run as for the morphology perturbations.

#### Transcript leakage

For the leakage simulations, we simulated 500 cells of two types, sender and other, in equal proportions on a 170 µm canvas. Each type expressed its own program of 50 genes, with a mean program activation of 2.1 in senders and 0.7 in others. Both types expressed 200 housekeeping genes, so that the panel had 300 genes as in the baseline. The coefficient of variation of the gamma distribution was set to near zero, so counts were effectively Poisson. Each transcript of a sender cell leaked with probability *p*_leak_ *∈* {0, 0.2, 0.4, 0.6}; cells labeled as other had no leaking transcripts. Each transcript was then reassigned to the polygon that contained it, so a leaked transcript was assigned to a neighboring cell or left unassigned. Other cells that contained at least one foreign transcript in any of the simulations were labeled as receivers. We ran *SegTraQ* as for the mixing simulations, with 1,000 permutations for the nucleus–cell similarity, the nucleus–cytoplasm similarity and the border admixture score.

#### Metric correlation

Spearman correlations between per-cell metrics (Extended Data Fig. 6) were computed on the cells of all simulated conditions pooled, using all cells with values for both metrics, and requiring at least 10 such cells.

### Volume metrics on Xenium tissue fold

We analyzed the Xenium Mouse Brain (fresh frozen, replicate 1) dataset [59] profiled with a 248-gene panel, which Tiesmeyer et al. also used in their paper on *ovrlpy* [15]. We segmented the cells with *Proseg*. We converted the Xenium output to *SpatialData* format with *spatialdata-io* [60], which also loaded the 12 DAPI *z*-planes for display. We compared the three-dimensional *Proseg* assignment with two projections, in which we reassigned transcripts to the two-dimensional *Proseg* polygon that contained them; either only the transcripts that *Proseg* had assigned to a cell (2D, assigned) or all transcripts (2D, all). Count tables were recomputed after reassignment. The reference was the Allen Brain Cell Atlas WMB-10Xv3 dataset [61]. We ran *SegTraQ*’s baseline, supervised and volume modules.

### Anomaly detection across CosMx fields of view

We analyzed the CosMx lung adenocarcinoma tissue microarray 1 (GSM9046088) [34], profiled with a 1000-plex gene panel, which we loaded with the CosMx reader of *spatialdata-io* [60]. We stored each field of view (FOV) as a separate *SpatialData* object, and ran all *SegTraQ* modules with control probes removed, but quality filtering disabled. Nucleus boundaries were not publicly available, so we did not compute any nucleus-based metrics. As a single-cell RNA sequencing reference, we used the lung adenocarcinoma dataset from Lee et al. [62], obtained from CZ CELLxGENE Discover [63, 64].

As part of the analysis, we excluded FOVs with a median of fewer than 100 transcripts per cell. For each remaining FOV, we computed seven summary features: the mean border admixture score, the mean top–bottom similarity, mean contamination strength, median RCTD contamination, median marker balanced accuracy, silhouette score and connectedness (the latter two were computed on transferred cell type labels). We converted each summary *x* into a robust *z*-score, (*x* −median(*x*))*/* MAD(*x*), where MAD is the median absolute deviation, scaled by 1.4826 to estimate the standard deviation under normality. We multiplied the *z*-score by +1 where larger values indicated better quality, and by −1 otherwise. We set missing values, including those of features with zero median absolute deviation, to 0. To avoid flagging positive outliers, we set all positive values to 0, so that only deviations towards poor quality contributed. We then fitted isolation forests [65] (*scikit-learn* [66], 300 trees) on these features with 200 random seeds. The anomaly score of an FOV was the mean of the negated scores returned by score_samples across seeds.

### Comparison of four segmentations on a Xenium dataset

We analyzed the Xenium human breast sample B2 (GSM9509160, series GSE311609) [25], measured with the 280-gene human breast panel. We used the scFFPE-seq dataset of Janesick et al. [1] (GSM7782698) as reference, annotated with the cell types from Zenodo record 20083116, as in [67].

We compared four segmentations, all of which used the Xenium nucleus segmentation. The first one was the default Xenium segmentation, read from the Xenium output into *SpatialData*. The second one was *Proseg. Proseg* removes transcripts that lie more than 60 µm from any initial cell centroid; we added these back as unassigned transcripts, so that all segmentations were evaluated on the same set of transcripts. The third segmentation method was *Segger* [28] v0.3.1, run with default parameters on the Xenium output. *Segger* assigns each transcript a candidate cell, but only counts transcripts whose similarity score exceeds a gene-specific threshold. It furthermore removes cells with fewer than 10 accepted transcripts from the count table, but not from the transcript table or the cell shapes. To make transcripts, polygons and the count table consistent, we set transcripts not considered in the count table to unassigned and removed the polygons of cells with fewer than 10 accepted transcripts. Fourth, we used *BIDCell* [27] v1.0.3, run with the Xenium nucleus polygons, rasterized at 1 µm per pixel, instead of a *Cellpose* nucleus segmentation. Perivascular, stromal, endothelial and myoepithelial cells were declared elongated. We trained for 2 epochs of 4,000 steps with a patch size of 48 and all loss weights set to 1; other parameters were left at their defaults. We ran all of *SegTraQ*’s modules.

For the count-matched comparison (Fig. 4e), we pooled the cells of all methods and binned them by octiles of transcripts per cell. Within each bin, we showed the mean of each metric per method, using only bins with at least 30 evaluable cells. The lowest octile was excluded because it contained only cells with fewer than 10 transcripts, for which *SegTraQ* does not compute these metrics. We ranked the methods within each bin on five per-cell metrics (marker balanced accuracy, contamination strength, RCTD contamination, border admixture score and top–bottom similarity) and averaged the ranks. For the category scores (Fig. 4f), we scaled each method summary *x* as (*x* − *x*_worst_)*/*(*x*_best_ − *x*_worst_) across the four methods. We then averaged the scaled values within three categories: coverage (percentage of unassigned transcripts, transcripts per cell and genes per cell), morphology (nucleus fraction and intersection over union) and expression purity. The expression purity category comprised marker balanced accuracy, contamination strength, RCTD contamination, border admixture score, top–bottom similarity, connectedness and silhouette score.

### Evaluation of Visium HD segmentations

We analyzed the Visium HD Human Ovarian Cancer (fresh frozen) dataset [36], profiled with the Visium Human Transcriptome Probe Set v2.1.0 (18,132 genes) and processed with *Space Ranger* v4.0.1, at 2 µm bin resolution with the default *Space Ranger* cell and nucleus segmentations. Data were loaded with *spatialdata-io* [60] v0.7.1. To obtain a transcript table for the default segmentation, the *SegTraQ* function `bins_to_transcripts` expands the bin-by-gene count matrix into one point per count at the bin centroid. It assigns each bin to the cell whose polygon contains the centroid, choosing the first cell if polygons overlap, and labels bins outside cells as unassigned. *Proseg* was run in Visium HD mode on the binned outputs and the *Space Ranger* barcode mappings. In this mode, *Proseg* places each count at its bin centroid and assigns counts individually, so counts from one bin can belong to different cells; we used these assignments directly. Because *Proseg* reports genes by symbol only, we removed duplicated gene symbols from both segmentations. We used the 17k Ovarian Cancer scFFPE dataset [68] as reference for the supervised metrics. We removed three tumor subclusters (MT-high Jun^+^/Fos^+^, inflammatory and VEGFA^+^ tumor cells), merged tumor cells with malignant cells lining cysts, and merged tumor-associated with stromal-associated fibroblasts. We ran all of *SegTraQ*’s modules, with quality filtering disabled because bins carry no quality values, and removed counts from deprecated probes (prefix `DEPRECATED`). The width of the border ring for the border admixture score was set to 0.3 instead of 0.2 times the cell radius, because the default ring contained too few bins. Count-matched comparisons followed the segmentation comparison above.

## Data availability

All data analyzed in this study are publicly available. The Xenium Mouse Brain dataset (Fresh Frozen Mouse Brain Replicate 1) is available from 10x Genomics (https://www.10xgenomics.com/datasets/fresh-frozen-mouse-brain-replicates-1-standard). The Allen Brain Cell Atlas WMB-10Xv3 dataset is available through the Allen Brain Cell Atlas (https://portal.brain-map.org/atlases-and-data/bkp/abc-atlas). The CosMx lung adenocarcinoma data are available from the Gene Expression Omnibus (GEO) under accession GSE299786 (sample GSM9046088). The lung adenocarcinoma reference is available from CZ CELLxGENE Discover (https://cellxgene.cziscience.com/collections/0bebef1a-4607-4584-9070-dacf89a0d635). The Xenium human breast data are available from GEO under accession GSE311609 (sample GSM9509160). The scFFPE-seq breast reference is available from GEO under accession GSM7782698, with cell-type annotations in Zenodo record 20083116 (https://zenodo.org/records/20083116). The Visium HD Human Ovarian Cancer (fresh frozen) and 17k Ovarian Cancer scFFPE datasets are available from 10x Genomics (https://www.10xgenomics.com/datasets/visium-hd-cytassist-gene-expression-ovarian-cancer-discovery-fresh-frozen; https://www.10xgenomics.com/datasets/17k-human-ovarian-cancer-scFFPE). The simulated data can be generated with the code below. The SegTraQ-annotated SpatialData objects required to reproduce all figures are available from BioStudies under accession S-BSST3610 (https://doi.org/10.6019/S-BSST3610).

## Code availability

*SegTraQ* is available at https://github.com/LazDaria/SegTraQ, with documentation at https://lazdaria.github.io/SegTraQ; all analyses used version 0.0.9. *STPuppeteer* is available at https://github.com/bdsc-tds/STPuppeteer, with documentation at https://stpuppeteer.readthedocs.io. Code to reproduce the simulations, analyses and figures is available at https://github.com/LazDaria/segtraq_analysis (release v1.0.0).

## Acknowledgments

We thank Elizabeth Purdom, Robert Gentleman, Mark Robinson, Raphael Gottardo, Helena L. Crowell and all members of the Huber group for their support and discussions. We thank the members of the GSK teams we worked with during the EMBL–GSK collaboration for helpful discussions and feedback. We thank the members of the Human Cell Atlas segmentation working group, in particular Naveed Ishaque, Niklas Müller-Bötticher, and Cecilia Cisar. We thank Luca Marconato, Ajayrama Kumaraswamy, and Tomaz Vieira for their support regarding the *SpatialData* framework. We also thank all collaborators and users who provided early feedback on *SegTraQ*.

## Contributions

D.L., M.M.-B. and M.E. conceptualized and developed the package with input from W.H. D.L. and M.M.-B. carried out the analysis presented in this paper. W.H. supervised the work. J.S. created *STPuppeteer*, which was used for simulation experiments. D.L., M.M.-B. and M.E. wrote the original draft with input from W.H. and J.S. All authors discussed the results and contributed to the final paper.

## Extended data

**Extended Data Figure 1.**
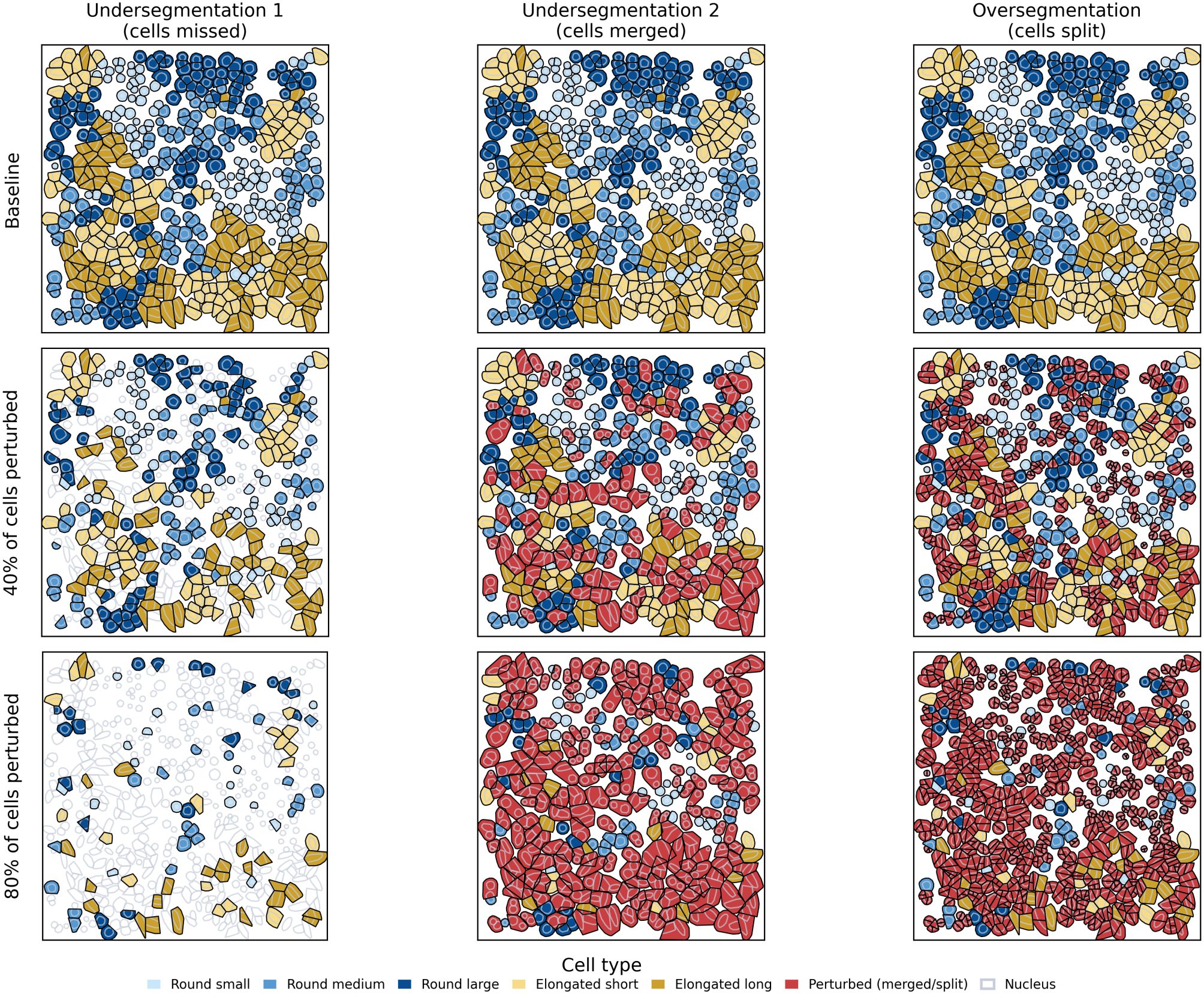
Simulated morphological perturbations. Cells are colored by simulated cell type; the five cell types differ in morphology. Columns show undersegmentation by cell removal (left), undersegmentation by cell merging (middle) and oversegmentation by cell splitting (right).

**Extended Data Figure 2.**
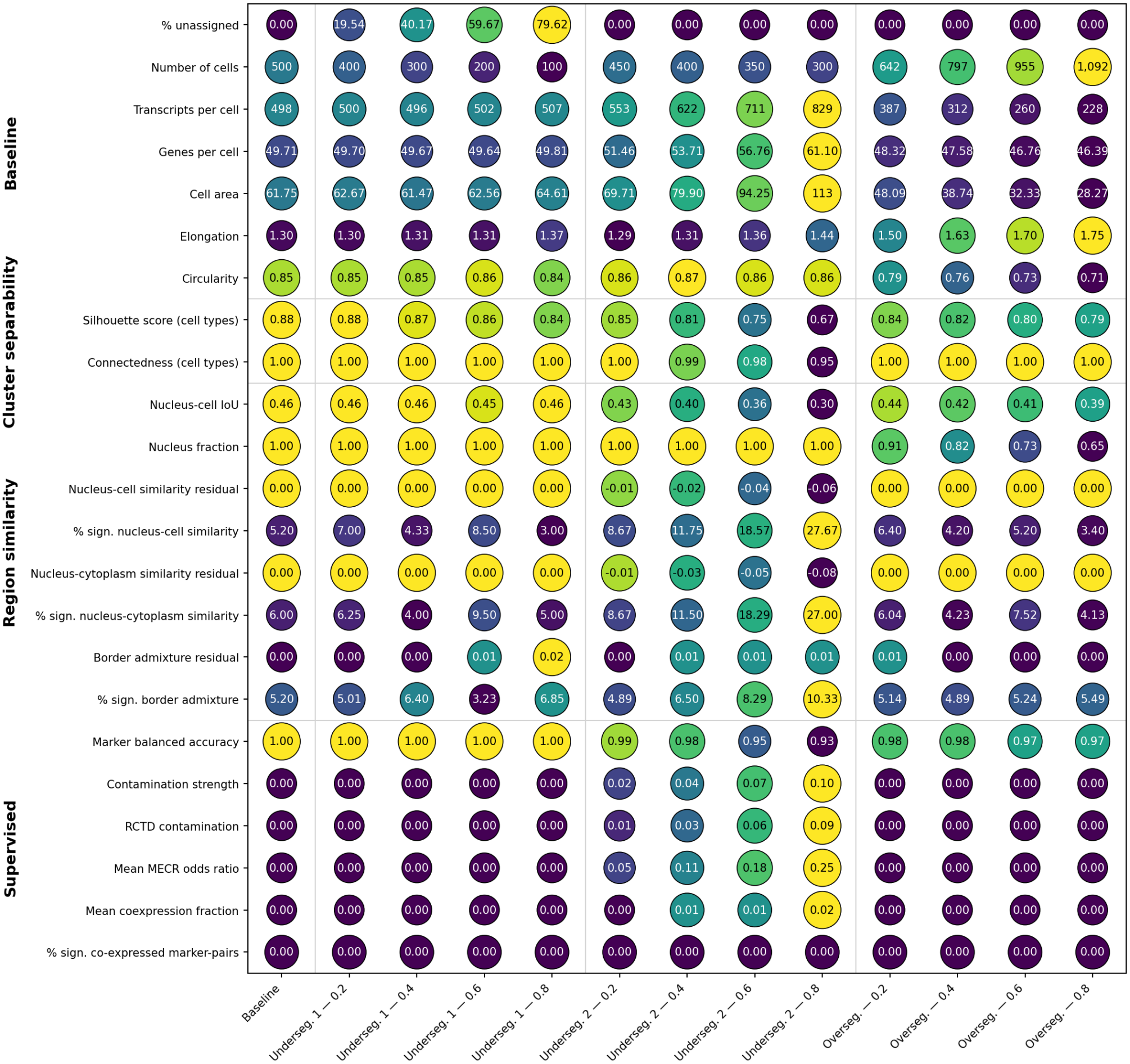
*SegTraQ* metrics across simulated morphological perturbations. Rows show metrics grouped by *SegTraQ* module; columns show the unperturbed baseline and increasing fractions (20–80%) of cells affected by removal (undersegmentation 1), merging (undersegmentation 2) or splitting (oversegmentation). Nucleus–cell similarity, nucleus–cytoplasm similarity and border admixture score are null-corrected values; the corresponding percentages give the cells with *p <* 0.05. For the mutually exclusive co-expression rate (MECR), the odds ratio quantifies co-expression of marker pairs expected to be mutually exclusive, with higher values indicating stronger violation of mutual exclusivity; the co-expression fraction is the fraction of cells detecting both genes of a pair, and the percentage gives the pairs with significant co-expression (adjusted *p <* 0.05). Within each metric, bubble size and color show the value min–max scaled across conditions; metrics that do not vary are shown at intermediate size and in the darkest color.

**Extended Data Figure 3.**
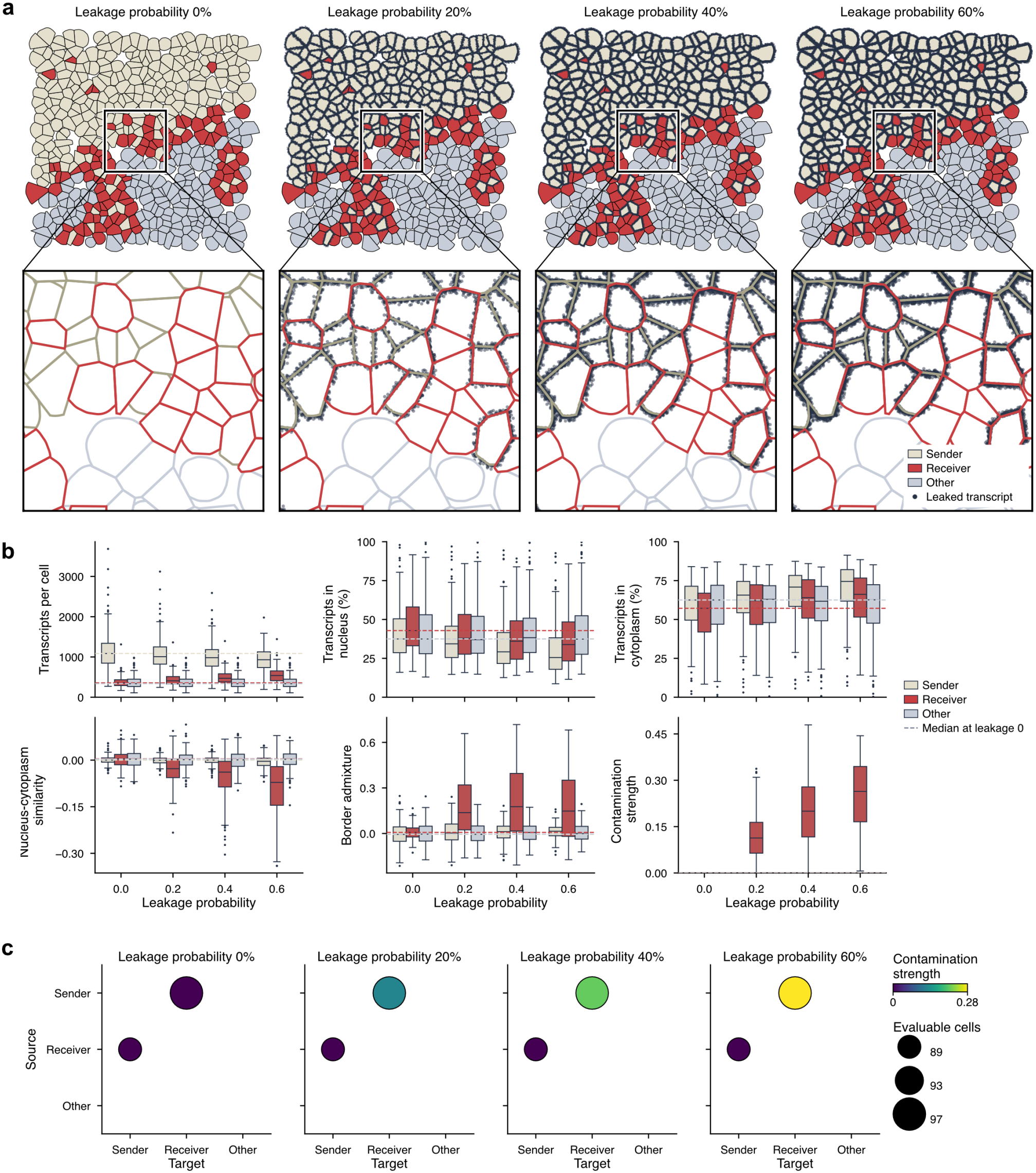
*SegTraQ* metrics capture spatial and cell-type-specific effects of simulated transcript leakage. **a**, Sender and receiver cells for leakage probabilities of 0–60%. Leaked transcripts are shown as black dots. **b**, Selected *SegTraQ* metrics across leakage probabilities for senders, receivers and other cells. Dashed lines indicate the median of each cell type at zero leakage. **c**, Contamination strength matrices show directed contamination from sender into receiver cells.

**Extended Data Figure 4.**
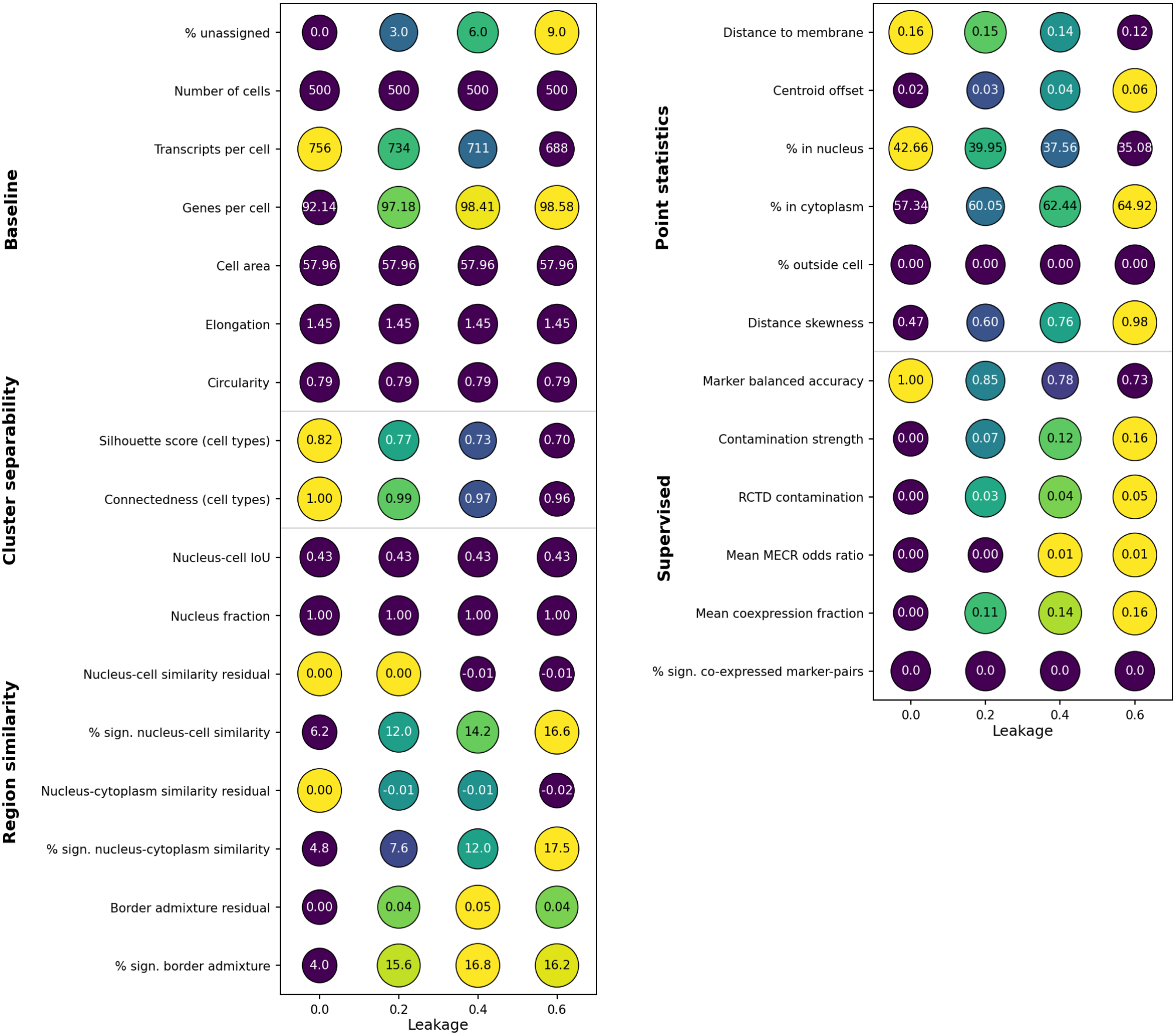
*SegTraQ* metrics across simulated transcript leakage. Rows show metrics grouped by *SegTraQ* module; columns show increasing leakage probabilities (0–60%) of sender transcripts. Metrics and display as in Extended Data Fig. 2. Because transcripts were reassigned to the polygon containing them, no assigned transcript lies outside its cell.

**Extended Data Figure 5.**
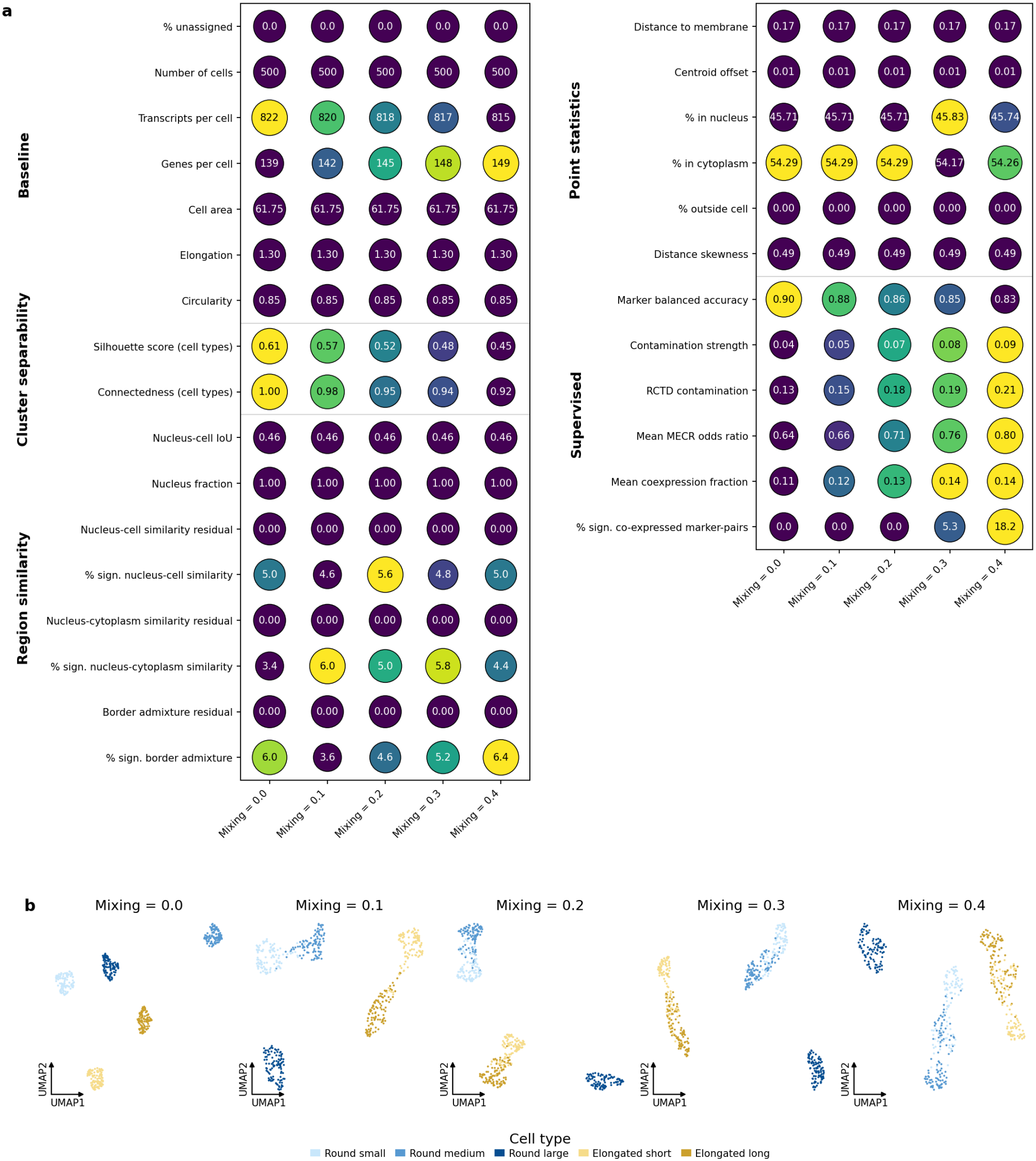
*SegTraQ* metrics across simulated expression mixing. **a**, Rows show metrics grouped by *SegTraQ* module; columns show increasing fractions (0–40%) of mixed cells among the cells of paired cell types. A mixed cell interpolates between the gene program of its own cell type and that of its partner cell type, while retaining its original cell type label. Round small cells were paired with round medium cells and elongated short with elongated long cells; round large cells were not mixed. Metrics and display as in Extended Data Fig. 2. **b**, Uniform manifold approximation and projection (UMAP) of the simulated cells for increasing mixing fractions.

**Extended Data Figure 6.**
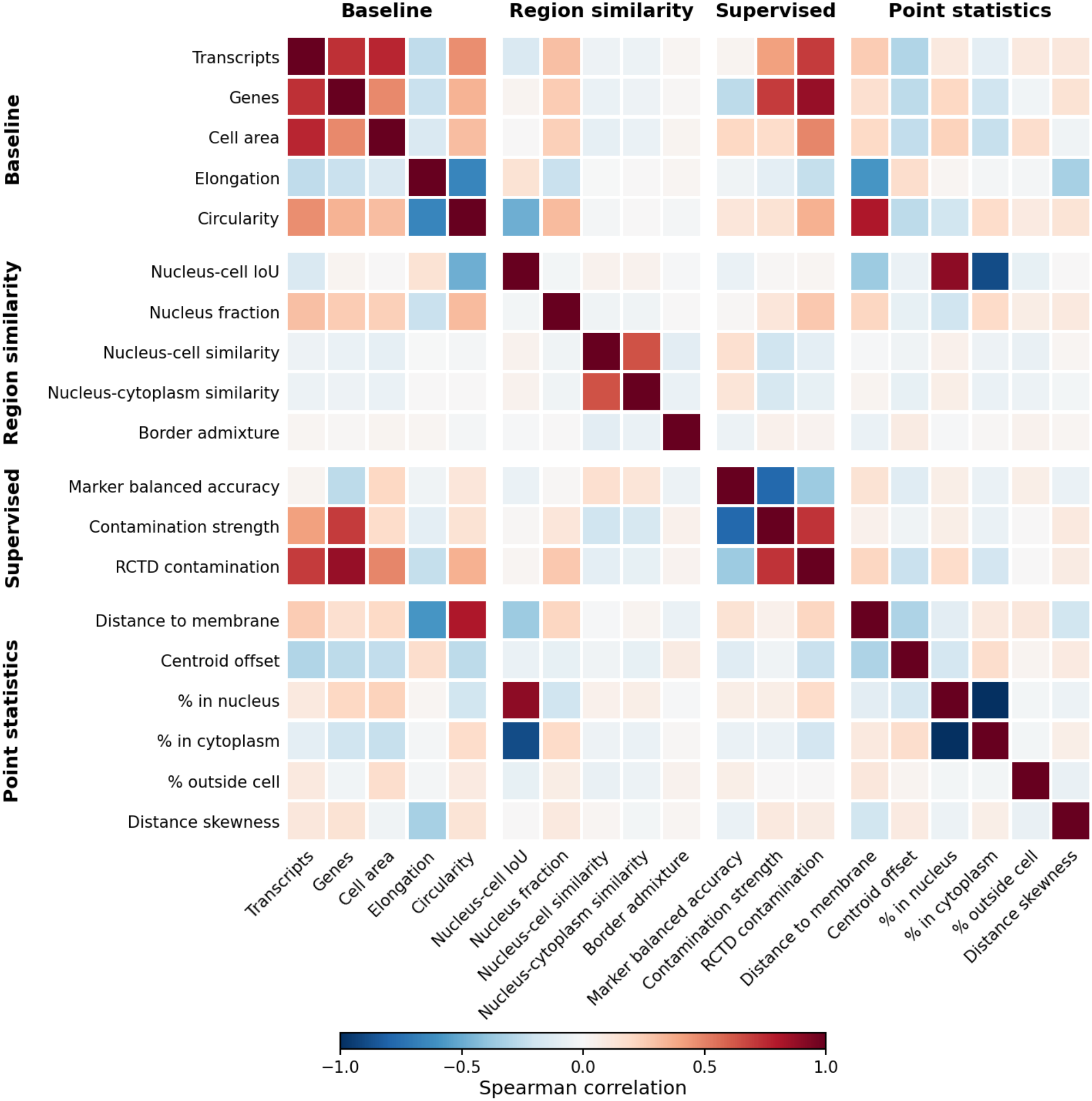
Correlations between *SegTraQ* per-cell metrics across simulated segmentation perturbations. Spearman correlations between per-cell metrics, pooled over the morphological, transcript leakage and expression mixing simulations (Methods). Metrics are grouped by *SegTraQ* module.

**Extended Data Figure 7.**
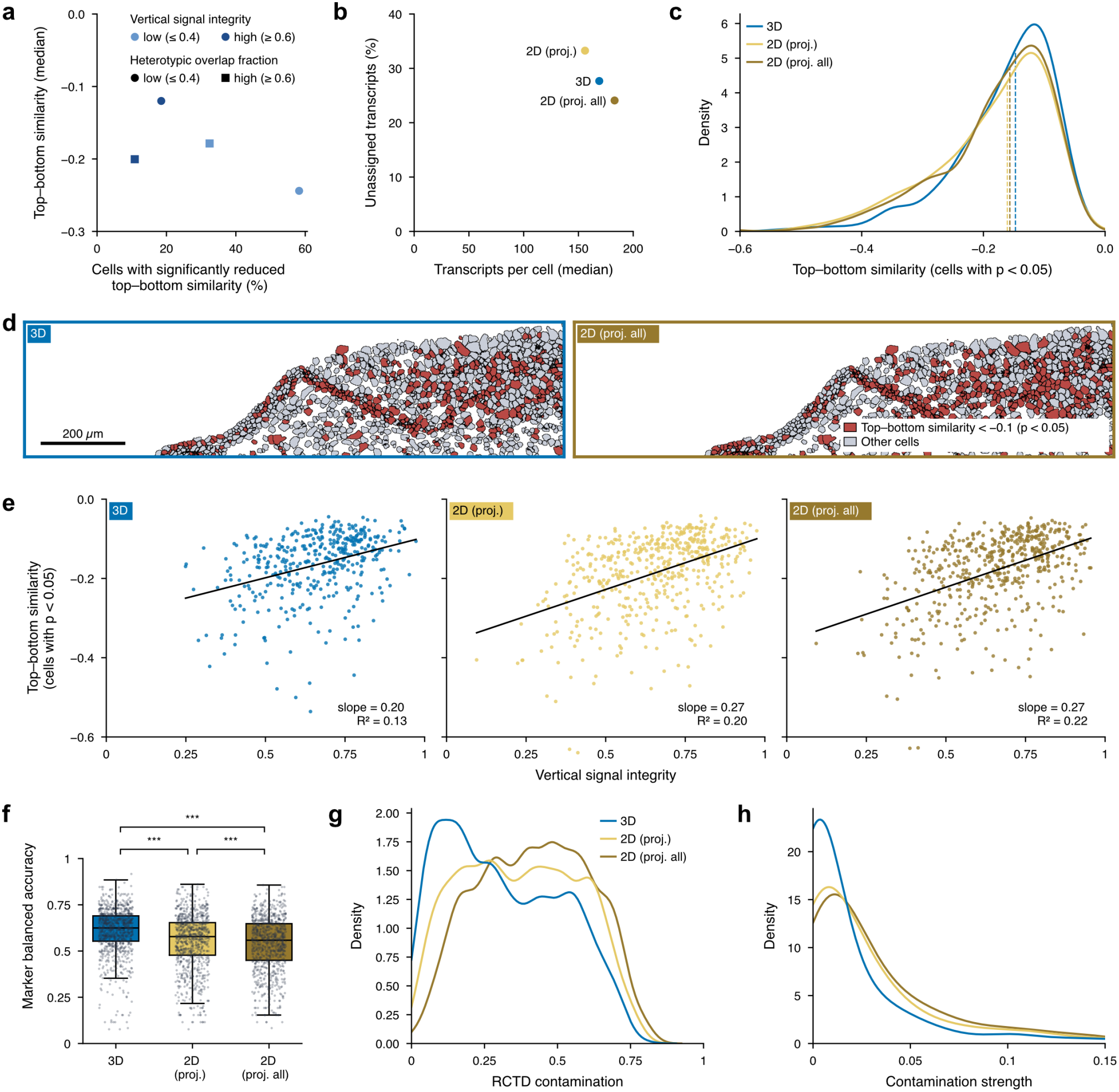
*SegTraQ* volume metrics distinguish three-dimensional from projected transcript assignment. **a**, Fraction of cells with significantly reduced top–bottom similarity (TBS) and median TBS of these cells, for cells with low or high vertical signal integrity (VSI) and heterotypic overlap fraction (HOF). **b**, Median number of transcripts plotted against the percentage of unassigned transcripts for the 3D assignment, the reassignment of transcripts assigned in 3D to the two-dimensional cell boundaries (2D proj.) and the reassignment of all transcripts to the same boundaries (2D proj. all). **c**, Top–bottom similarity of cells with significantly reduced TBS in the tissue fold. **d**, Cells with significantly reduced TBS below *−*0.1 in the tissue fold, for the 3D (left) and 2D proj. all (right) assignments. **e**, Mean VSI vs. TBS per cell in the tissue fold. Lines show linear fits, with slope and coefficient of determination (*R*^2^) per assignment. **f**, Marker balanced accuracy in the tissue fold. Significance was assessed with pairwise Wilcoxon signed-rank tests on the same cells, Holm-corrected for three comparisons; ***: adjusted *p <* 0.001. **g**, RCTD contamination in the tissue fold. **h**, Contamination strength in the tissue fold. TBS values are null-corrected; significantly reduced means permutation *p <* 0.05 (Methods).

**Extended Data Figure 8.**
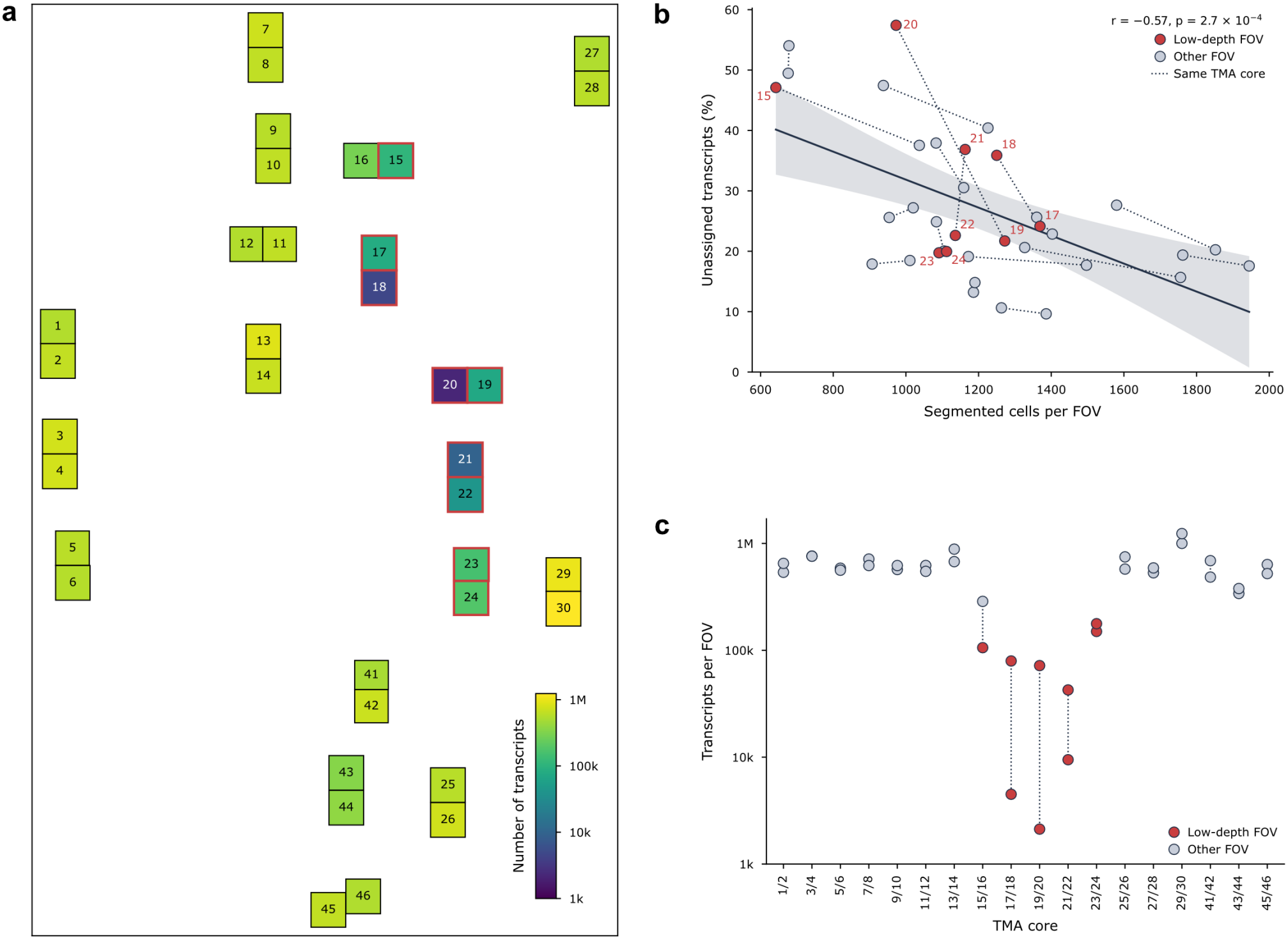
Baseline metrics across the CosMx tissue microarray. **a**, Layout of the tissue microarray (TMA). Each core comprises two fields of view (FOVs), labeled by FOV number and colored by the number of transcripts (logarithmic scale). Low-depth FOVs are outlined in red. **b**, Percentage of unassigned transcripts against the number of segmented cells per FOV. Low-depth FOVs are shown in red and labeled by FOV number. Dotted lines connect the two FOVs of a TMA core. The solid line shows a linear regression fit with its 95% confidence band, and the Pearson correlation coefficient *r* and its *p* value are given at the top. **c**, Number of transcripts per FOV (logarithmic scale) for each TMA core. Low-depth FOVs are shown in red. Dotted lines connect the two FOVs of a core.

**Extended Data Figure 9.**
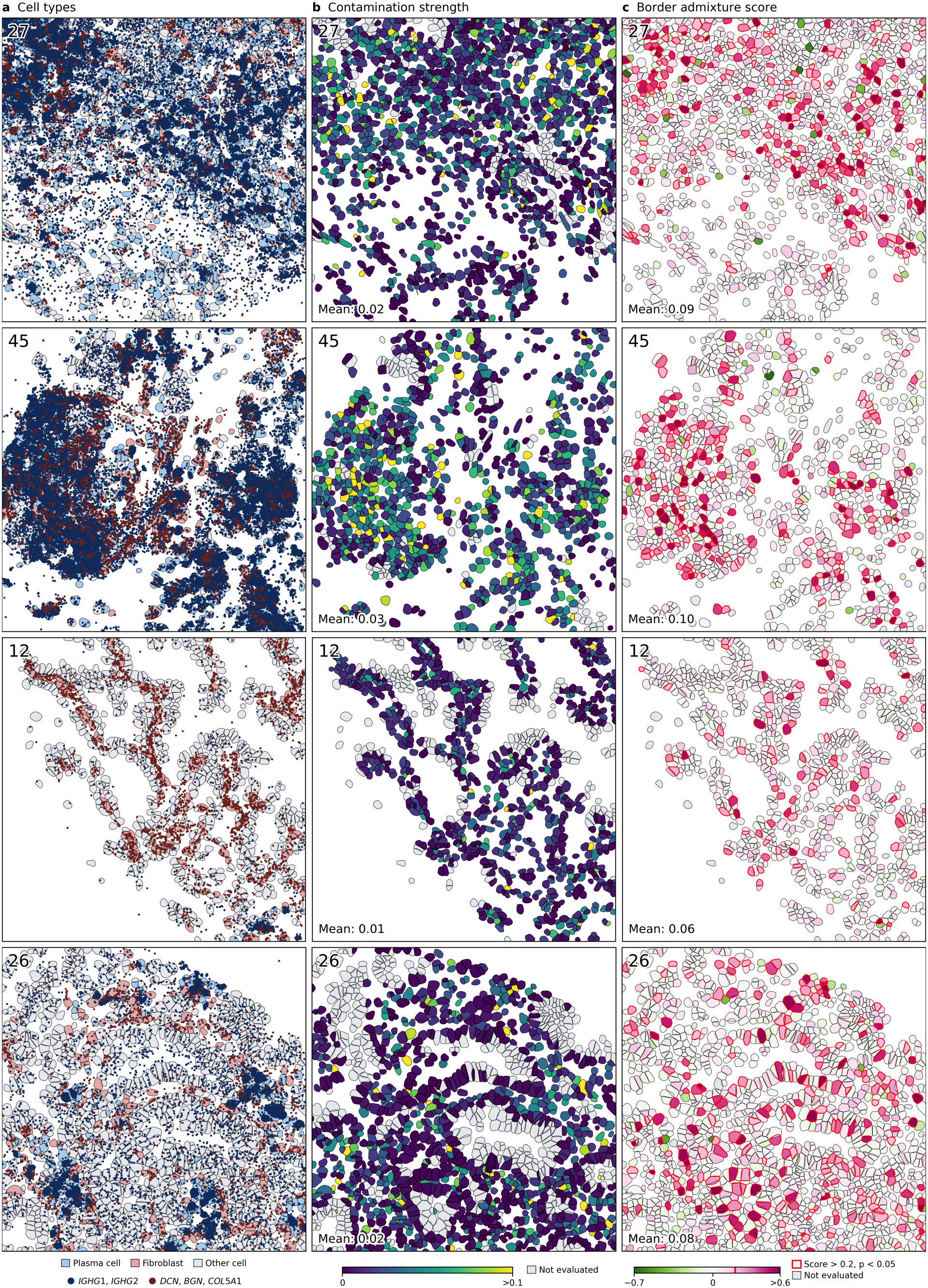
Contamination in four FOVs. Rows show FOVs 27 and 45, which had high anomaly scores, and FOVs 12 and 26, which had low anomaly scores. **a**, Cell boundaries of plasma cells are colored in dark blue and of fibroblasts in dark red, with transcripts of plasma cell genes (*IGHG1, IGHG2*; dark blue) and fibroblast genes (*DCN, BGN, COL5A1*; dark red) overlaid. **b**, Cells colored by contamination strength. Cells that were not evaluated are shown in gray. **c**, Cells colored by border admixture score. Cells with a score above 0.2 and *p <* 0.05 are outlined in red. Cells that were not evaluated are shown in gray.

**Extended Data Figure 10.**
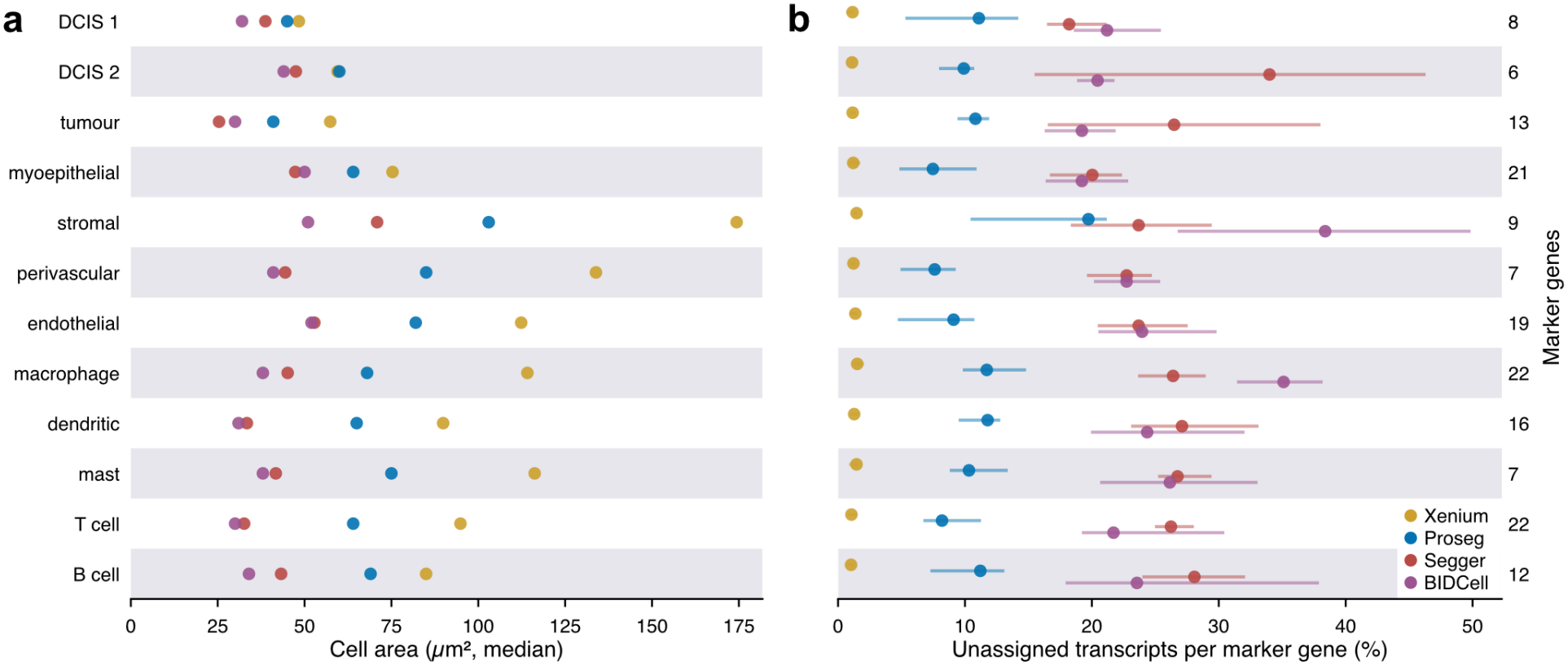
Signal loss and cell size per cell type across segmentation methods. **a**, Median cell area per cell type. **b**, Percentage of unassigned transcripts for the positive marker genes of each cell type, shown as median and interquartile range across genes; the number of marker genes is indicated for each row.

**Extended Data Figure 11.**
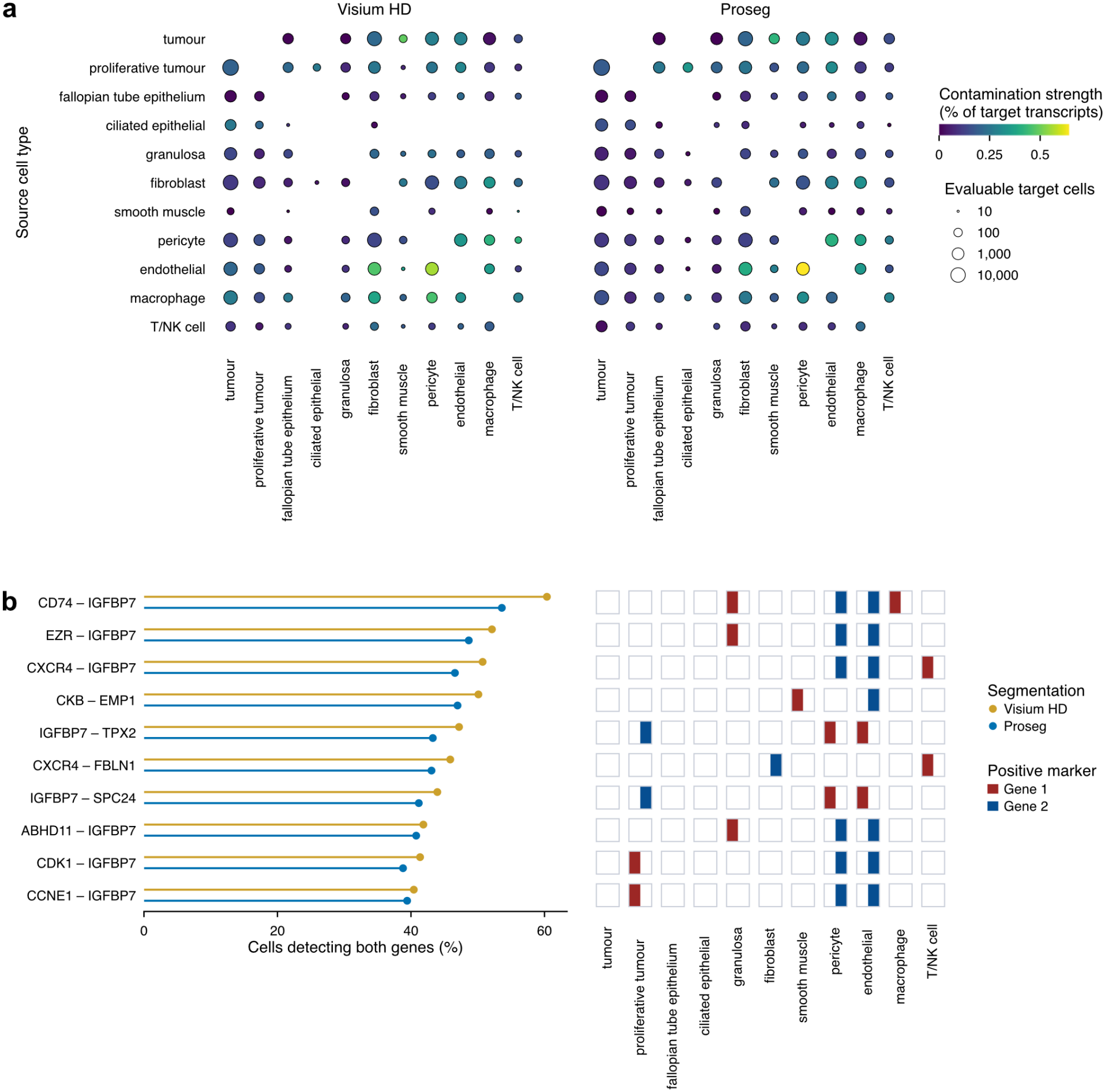
Sources of contamination and summary of *SegTraQ* metrics on Visium HD data. **a**, Contamination strength from source cell types (rows) into target cell types (columns) for the default Visium HD segmentation and *Proseg*. Color shows the mean fraction of a target cell’s transcripts that are negative markers of its own cell type and positive markers of a neighboring source cell type; dot size (log scale) shows the number of evaluable target cells. Entries with fewer than 10 evaluable cells are not shown. **b**, Mutually exclusive marker pairs most often detected together in a cell. For each method, pairs with significant positive association (Benjamini–Hochberg-adjusted *p <* 0.05, odds ratio *>* 1; Methods) were ranked by the fraction of cells detecting both genes; the ten top pairs of each method are ordered by their mean across methods. Squares show the cell types for which gene 1 and gene 2 are positive markers.

**Extended Data Table 1.** *SegTraQ* metrics per segmentation method. *↑*/*↓*, higher/lower is better; bold, best method per metric; ^*†*^, not used for the category scores in Fig. 4f. Per-cell metrics are means over all cells of a method; cell area is the median.

| Metric |  | Xenium | Proseg | Segger | BIDCell |
|---|---|---|---|---|---|
| *Coverage* |  |  |  |  |  |
| Unassigned transcripts (%) | ↓ | **1.2** | 8.5 | 19.7 | 22.0 |
| Transcripts per cell | ↑ | **64.1** | 62.9 | 62.8 | 50.6 |
| Genes per cell | ↑ | **30.2** | 26.0 | 27.7 | 24.1 |
| Cells (thousands)<sup>†</sup> |  | 148.2 | 139.8 | 122.9 | 148.2 |
| *Morphology* |  |  |  |  |  |
| Nucleus fraction | ↑ | 0.975 | 0.843 | 0.859 | **1.000** |
| Nucleus–cell Intersection over Union | ↑ | 0.342 | 0.334 | 0.475 | **0.749** |
| Cell area (median, µm<sup>2</sup>)<sup>†</sup> |  | 84 | 69 | 48 | 37 |
| *Expression purity* |  |  |  |  |  |
| Marker balanced accuracy | ↑ | 0.565 | **0.596** | 0.560 | 0.558 |
| Contamination strength | ↓ | 0.0111 | **0.0060** | 0.0083 | 0.0086 |
| RCTD contamination | ↓ | 0.298 | 0.226 | **0.220** | 0.279 |
| Border admixture | ↓ | 0.034 | **0.005** | 0.021 | 0.020 |
| Top–bottom similarity | ↑ | −0.035 | **−0.025** | −0.028 | −0.033 |
| Cluster connectedness | ↑ | 0.454 | **0.537** | 0.518 | 0.481 |
| Silhouette score | ↑ | 0.056 | **0.089** | 0.071 | 0.060 |

**Extended Data Table 2.** SegTraQ metrics for the default Visium HD and *Proseg* segmentation. *↑*/*↓*, higher/lower is better; bold, best method per metric. Per-cell metrics are means over all cells of a method; cell area is the median.

| Metric |  | Visium HD | Proseg |
|---|---|---|---|
| *Coverage* |  |  |  |
| Unassigned transcripts (%) | ↓ | 15.3 | **0.7** |
| Transcripts per cell | ↑ | 3837 | **4499** |
| Genes per cell | ↑ | 2219 | **2302** |
| Transcript density (per µm<sup>2</sup>) |  | 33.0 | 31.4 |
| *Morphology* |  |  |  |
| Cell area (median, µm<sup>2</sup>) |  | 112 | 108 |
| *Expression purity* |  |  |  |
| Marker balanced accuracy | ↑ | 0.507 | **0.519** |
| Contamination strength | ↓ | 0.0027 | **0.0025** |
| RCTD contamination | ↓ | 0.469 | **0.442** |
| Border admixture | ↓ | 0.0063 | **0.0013** |
| Connectedness (cell types) | ↑ | 0.219 | **0.233** |
| Silhouette score (cell types) | ↑ | 0.0021 | **0.0163** |

